# Phosphorylation-dependent recognition of an N-terminal tau motif by single-domain antibodies

**DOI:** 10.64898/2026.12.29.777274

**Authors:** Evangelia Manousaki, Elian Dupré, Mariagrazia Scarano, Raphaelle Caillierez, Leila Heidsieck, Coraille Formentin, Marine Nguyen, Sarah Leclercq, Justine Mortelecque, David Blum, François-Xavier Cantrelle, Jean-Christophe Rain, Luc Buée, Isabelle Landrieu, Clément Danis

## Abstract

The selective recognition of a phosphorylated motif within an intrinsically disordered protein presents a challenging molecular problem. The target is conformationally heterogeneous, locally repetitive, and charged. The discriminating feature is one or two phosphate groups carried by a short, flexible segment. Tau is an extreme case of this problem. Its phosphorylation governs both its physiological functions and its assembly into the filaments found in Alzheimer’s disease and other tauopathies. Anti-tau antibodies targeting phosphorylated epitopes are used both to detect tau and in immunotherapies. In this context, we developed new single-domain antibodies (VHHs) that target and track phosphorylated tau epitopes. In this study, we characterized eight different VHHs, most of which target a poorly described N-terminal tau epitope that includes pS46 and/or pT50 (TauN-P VHHs), as demonstrated by nuclear magnetic resonance spectroscopy. Interaction studies using surface plasmon resonance and yeast display demonstrated a strong affinity within the nanomolar range for three of the TauN-P VHHs. These VHHs were also selective for tau carrying these residues over unmodified or otherwise phosphorylated tau. Based on this in vitro characterization, we engineered three TauN-P VHHs into minibodies. These provided robust immunological probes for detecting hyperphosphorylated tau in transgenic THY-tau mouse models of tauopathy. The TauN-P minibodies efficiently labeled phosphorylated tau in the hippocampus of mouse brains, consistent with the presence of this epitope in these samples. These results validate TauN-P minibodies as probes to investigate the role of this understudied epitope in tau physiopathology.

## Introduction

Phosphorylation creates binding epitopes and regulates protein function. Selectively recognizing a phosphorylated site with a protein binder is a challenging molecular task. This problem becomes markedly harder when the target is intrinsically disordered. Disordered regions are major sites of combinatorial post-translational modification in cellular signaling (Wright & Dyson, 2015). Phosphorylation acts there by reshaping conformational ensembles and electrostatics rather than by modifying a defined binding surface (Bah & Forman-Kay, 2016). The epitope then has no fixed conformation, is often embedded in repetitive, low-complexity sequences, and the phosphate groups that must be discriminated may be located within charged stretches. Thus, electrostatic forces alone are a poor guide to specificity. When structures of phospho-specific antibody complexes are available, the contacts extend beyond the modified residues themselves (Malia et al., 2016). The microtubule-associated protein tau is an extreme instance of this problem, and one of considerable practical importance. The human tau protein was initially described as an intracellular, neuronal microtubule-associated protein that induces tubulin polymerization and microtubule stabilization (Barbier et al., 2019; Weingarten et al., 1975). It is now considered as a pleiotropic protein that has been shown to be located in various cellular compartments and to play multiple roles in neuronal cells (Guo et al., 2017). A key structural feature of tau is its intrinsic disordered properties. As such, tau undergoes many post-translational modifications (Nordbeck et al., 2026), including phosphorylation (Wesseling et al., 2020). Phosphorylation can regulate tau functions, such as decreasing its affinity for microtubules (Barbier et al., 2019; Biernat et al., 1993; Sengupta et al., 1998). However, hyperphosphorylation of tau is associated with tau aggregation in neurons and is a major hallmark of Alzheimer’s disease (AD) and a group of diseases called tauopathies (Grundke-Iqbal et al., 1986; Price et al., 2026). The mechanisms leading to these filamentous tau species are not fully understood, but different molecular features, including post-translational modifications such as phosphorylation, have been proposed to be involved in tau aggregation (Despres et al., 2017). A specific combination of tau phosphorylation may be sufficient to form the tau C-shaped fold found in AD fibrils (Lövestam et al., 2026). Additionally, specific tau phosphorylation patterns are associated with its seeding capacity, which corresponds to its ability to recruit normal tau into tau fibrils that accumulate in neurons during tauopathies (Dujardin et al., 2018, 2020; Kasen et al., 2025).

Due to its central role in tauopathies, many studies have been devoted to characterize the pattern of tau phosphorylation. The most recent large-scale proteomic analysis revealed the specificity of phosphorylation in various tauopathies, disease stages, and patient-specific clinical presentations. This opens the door to more tailored therapeutic approaches (Kumar et al., 2026; Wesseling et al., 2020).

The detection of tau phosphorylation has been a central aspect to many research experiments in this field, emphasizing the crucial role of antibodies. Historically, a collection of monoclonal immunoglobulin G (IgG) antibodies was selected following immunization with tau filaments from brains with AD (Mercken et al., 1992). These antibodies reveal, using immunochemistry, the paired helical filaments that are characteristic of aggregated tau in neurons and the disease progression in different brain regions (Braak & Braak, 1991; Goedert et al., 1995). Recently, tau phosphorylation has again taken center stage in the development of fluid-based diagnostic assays. For example, pT217 (phospho-threonine 217 of tau) shows a strong correlation with Aβ and tau accumulation in the brain (Teunissen et al., 2025). In the therapeutic field, IgGs that bind to pS422 (phospho-serine 422 of tau) and to pS396/pS404 (the PHF1 epitope), among others, have demonstrated the ability to reduce tau pathology in preclinical mouse models (Collin et al., 2014; Troquier et al., 2012). Meanwhile, phosphotau-specific antibodies have entered the early stages of clinical trials (Galpern et al., 2024; Sol et al., 2025).

This establishes the tremendous interest in antibodies against phosphorylated tau in both research and clinical settings. However, obtaining these phosphotau-specific antibodies is difficult and requires immunization of an animal. Compared with the widely used antibodies directed against tau proline-rich region, probes targeting phosphorylation within the N-terminal region remain scarce.

A new type of immunological tool has emerged in the broad field of immunology: single-domain antibodies, also known as VHHs, i.e. variable heavy chain of heavy chain only antibodies (Hamers-Casterman et al., 1993). VHHs have gained significant interest in the study of central nervous system diseases due to their valuable properties, such as their ability to reach the brain more effectively than classical IgG antibodies (Oosterlaken et al., 2025), and modularity, which allows for their engineering to facilitate the crossing of the blood-brain barrier (Abskharon et al., 2023). VHHs are developed to study, and potentially treat, psychiatric diseases, such as schizophrenia (Oosterlaken et al., 2025). They are also being explored in the field of neurodegenerative diseases, such as the AD field, with the development of VHHs targeting the BACE1 enzyme or the Aβ amyloid peptide (Marino et al., 2022; Morgado et al., 2012). VHHs targeting tau have also been developed as detection tools in imaging (Jiang et al., 2023; Li et al., 2016) or as therapeutic molecular probes (Benn et al., 2024; Danis et al., 2025; Jiang et al., 2026).

Importantly, VHHs can be obtained through immunization or from synthetic libraries. This opens the door to exploring more tau phosphorylation sites and providing new biomarkers. However, identifying a VHH that is specific to one tau phosphorylation site is still difficult due to tau’s disordered nature, its numerous phosphorylation sites, and its repeated sequences. To our knowledge, only one VHH directed against a tau phosphorylation site has been described to date, which binds pS422 (Li et al., 2016).

In this study, we screened a synthetic VHH library using a recombinant tau protein phosphorylated in vitro by rat brain extract, a preparation carrying approximately twenty phosphorylation sites along the sequence (Qi et al., 2016). We identified a family of VHHs with different complementarity-determining regions (CDRs). Despite this divergence, nuclear magnetic resonance (NMR) spectroscopy epitope mapping shows that most of them converge on one short N-terminal segment encompassing pS46 and pT50 (TauN-P VHHs), and all of them share two strictly conserved arginine residues flanking their CDR3 loop. Three of the TauN-P VHHs exhibit high affinity down to the nanomolar range and marked selectivity for brain extract-phosphorylated tau, as they do not bind to unphosphorylated tau or ERK-phosphorylated tau, which lacks this specific combination of phosphorylation. We demonstrate that, when functionalized as minibodies (Mbs or (VHH-Fc)_2_), the TauN-P VHHs detect hyperphosphorylated tau in a transgenic tau mouse model. This indicates that the epitope is accessible within a complex neural environment under pathological conditions. These results not only provide novel immunological probes to extend the toolkit for studying tau phosphorylation but also provide insight into how a small single-domain scaffold achieves selective, phosphorylation-dependent recognition of a motif within an intrinsically disordered protein.

## Results

### TauN-P VHHs have different CDR sequences and recognize an N-terminal phosphorylated tau epitope

To generate VHHs targeting phosphorylated tau epitopes, we performed the screening of a synthetic phage display library of humanized llama single domain antibodies (Moutel et al., 2016) against a preparation of biotinylated recombinant tau2N4R (tau) proteins that were previously phosphorylated *in vitro* using rat brain extract. Unphosphorylated tau was used for library depletion. All subsequent characterization was performed with tau phosphorylated *in vitro* by mouse brain extract (MBE), which yields a comparable phosphorylation pattern (**Figure S1**) as reported previously (Qi et al., 2016). In both cases, the MBE-phosphorylated tau protein has approximately 20 phosphorylation sites throughout its sequence (Qi et al., 2016). After cross-validation by non-absorbed phage enzyme-linked immunosorbent assay, eight VHHs (TauN-P VHHs) were selected for their specific binding to the phosphorylated tau for further analysis. Sequence alignment showed that the TauN-P VHHs have distinct CDR1, 2 and 3 (**Figure 1**). Interestingly, two arginine residues that define the beginning and the end of the CDR3 variable loop appeared to be strictly conserved among the VHHs. Definition of the region recognized by each of these VHHs was a first step in assessing their properties. We used NMR spectroscopy to identify the epitope recognized by each VHH, based on resonance perturbation mapping in two-dimensional ^1^H, ^15^N spectra of ^15^N-tau phosphorylated by MBE. Interaction is evidenced by a perturbation of resonances, which can be a modification of either the chemical shift value and/or of the peak intensity, in the presence of a VHH, compared to the reference spectrum corresponding to tau in solution. Most of the resonances from the 2D spectrum of phosphorylated tau have already been assigned to a specific amino acid residue in tau sequence, including the phosphorylated ones (Lippens et al., 2004; Mukrasch et al., 2009; Qi et al., 2016) (**Figure S1**). Interestingly, despite having a distinct CDR3 recognition loop (**Figure 1**), the VHHs G10-1, C9-1, E5-1, and F9-1 affected similar resonances in the MBE-phosphorylated tau spectrum. These resonances corresponded to residues _41_AGLKESPLQTPT_52_ within the N-terminal domain (region N1), including broadened resonances corresponding to phosphorylated residues S46 and T50 (**Figures 2 and S2-S4**). The other VHHs also seemed to affect the same region, although the precise recognized epitope was more difficult to identify. VHH C3-1, F10-1, and D10-1 mostly affected residue pS46 (**Figures S5-S7**). VHH F11-2 did not affect resonance corresponding to phosphorylated residue (**Figure S8**).

**Figure 1:**
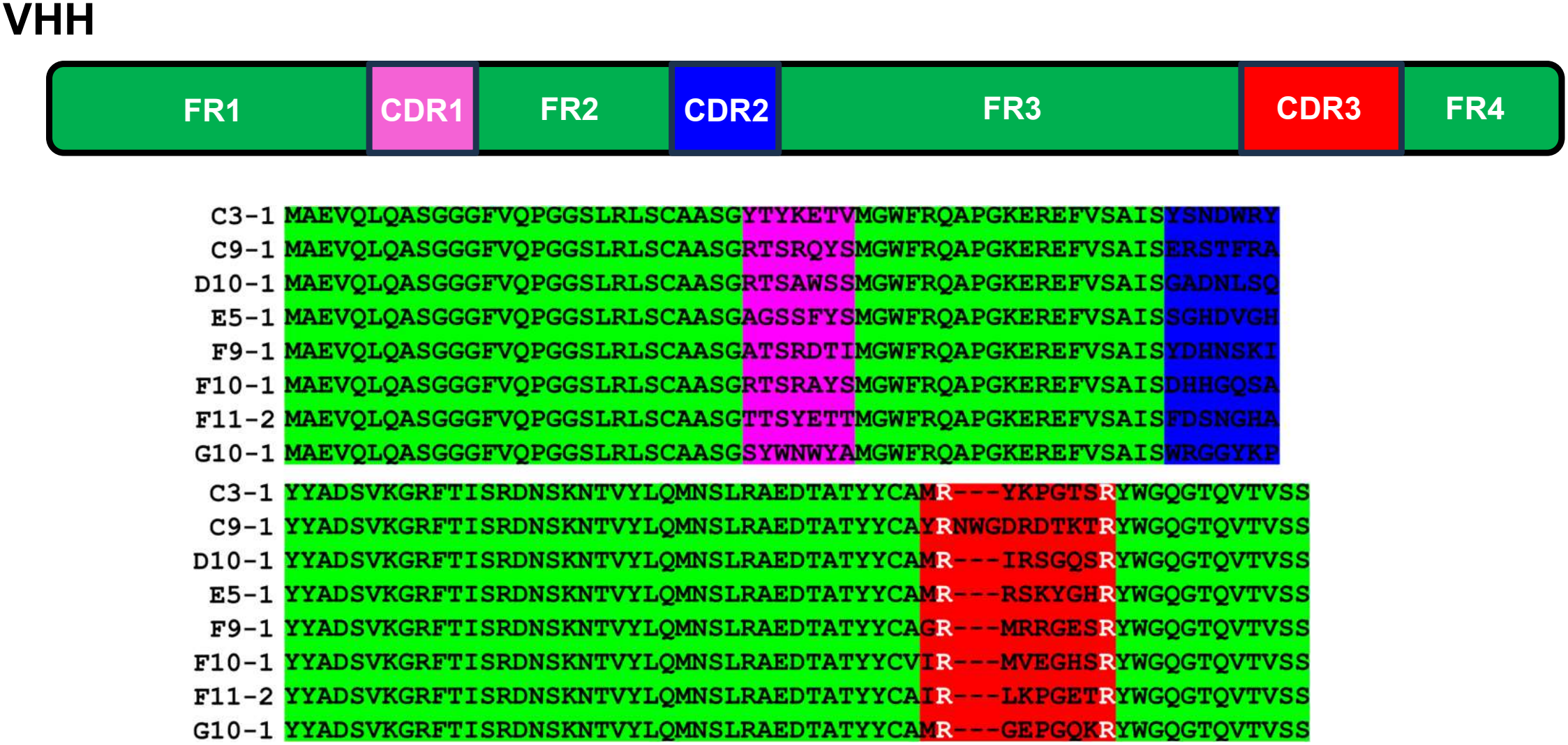
Schematic representation of a VHH structure and sequence alignment of the TauN-P VHHs. A VHH is the variable fragment of an antibody that lacks a light chain (Hamers-Casterman et al., 1993). The VHH structure includes four conserved parts, or frameworks (FRs), which are represented in green. There are three variable loops, or complementarity-determining regions (CDRs). The CDR3 sequence, shown on red background, is the major driver of epitope specificity. CDR loops 1 and 2 sequences are shown on pink and blue backgrounds, respectively. The conserved arginine residues within the CDR3 are highlighted in white.

**Figure 2:**
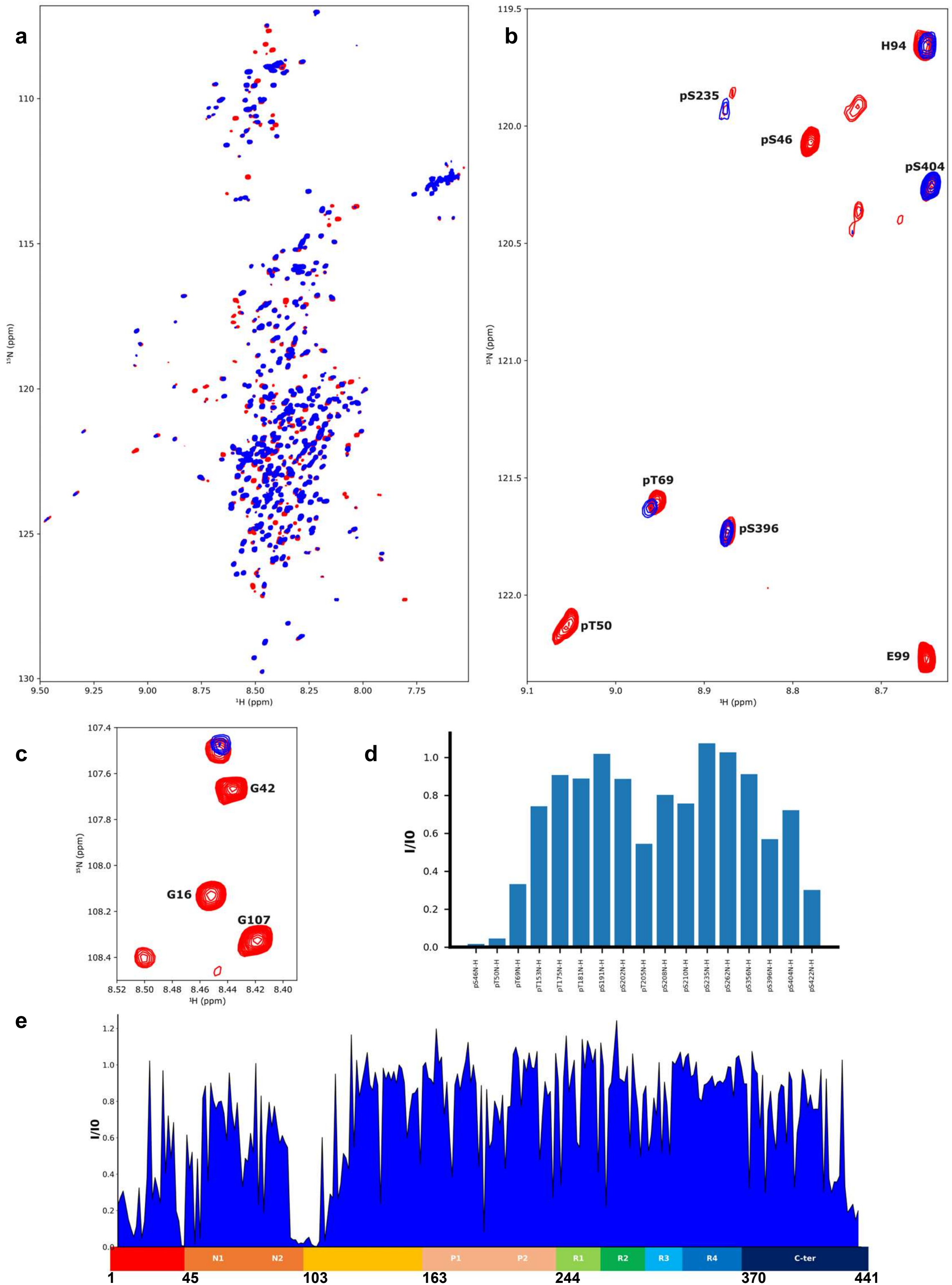
Two-dimensional NMR experiments of MBE-phosphorylated tau in the presence of VHH G10-1. **a-c**. 2D ^1^H, ^15^N HSQC **a.** full spectrum and **b-c** enlarged spectral regions of MBE-phosphorylated tau in red and of MBE-phosphorylated tau mixed with unlabeled VHH G10-1 overlayed in blue **d**. Normalized signal intensities (I/I0) of resonances reported along the phosphorylated tau residues or **e**. reported along the tau amino acid sequence. **d-e** I0 and I correspond to the resonance intensity when tau is free in solution (I0) or mixed with an equimolar amount of VHH G10-1 (I). Resonances that mostly corresponded to the N-terminal region were broadened beyond detection (I close to 0), as compared to the control spectrum (I0 reference close to 1).

Addition of each of the VHHs also affected tau resonances corresponding to residues _97_IPEGTTAEEAGIGDTPS_113_ located in the N-terminal domain, and to a lesser extent, the very C-terminal part of tau corresponding to residues 396 to 441 (**Figures 2** and **S2-S8**). In order to determine whether the binding of the VHHs to these regions was associated to the binding to the phosphorylated residues, we performed NMR experiment using ^15^N-non-phosphorylated tau, in interaction with two of these VHHs, here E5-1 and G10-1 (**Figures S9-S10**). Both VHHs mainly affected resonances corresponding to residues _97_IPEGTTAEEAGIGDTPS_113_. Additional broadened resonances were also observed with VHH G10-1, corresponding to residues _41_AGLKESPLQTPT_52_, and to a lesser extent, the final 25 amino acid residues. These observations suggest that the TauN-P VHHs bind the pS46-pT50 epitope, and additional tau N- and C-terminal regions, in the NMR experimental conditions.

### TauN-P VHHs strongly bind and are selective to brain-extract phosphorylated tau containing phosphorylated S46 and T50 residues

Having demonstrated that the TauN-P VHHs bind to an N-terminal phosphorylated epitope, we next determined their affinity toward phosphorylated tau and explored the specificity of this binding. To this end, we used surface plasmon resonance (SPR) experiments to determine the affinity of the interaction between MBE-phosphorylated tau and the TauN-P VHHs. To assess the binding selectivity, we measured in parallel the interactions of the TauN-P VHHs with preparations of non-phosphorylated tau and recombinant tau phosphorylated by the kinase ERK2 (ERK-phosphorylated tau). ERK-phosphorylated tau has multiple phosphorylation sites overlapping with those found in MBE-phosphorylated tau, but not all, as is the case for pS46 and pT50, as shown by NMR analysis (**Figures S1 and S11**) (Qi et al., 2016). The kinetic parameters of the tau-VHH interactions were characterized with biotinylated tau2N4R phosphorylated or not on the surface of a streptavidin-functionalized chip. VHHs were tested as analytes in single-cycle kinetics (SCK), which consists of increasing the analyte concentration in five consecutive injections, with a long dissociation time and no regeneration between injections (**Figure S12**). Seven of the eight VHHs bound MBE-phosphorylated tau, with dissociation equilibrium constants (K_D_s) ranging from 0.7 to 244 nM, and showed no measurable binding to unphosphorylated or ERK-phosphorylated tau, with the exception of C3-1 (**Table 1**). No binding response was detected for F11-2 in any condition. VHHs E5-1, C9-1 and G10-1 showed the best selectivity and affinity for MBE-phosphorylated tau with K_D_s of 64, 4.6 and 0.7 nM, respectively (**Table 1**, **Figures 3a and S12**). VHH C3-1 looked to be the least selective as we also estimated strong affinity for tau and ERK-phosphorylated tau despite a global lower resonance unit (RU) response (**Figure S12**). We also examined the binding of the two VHHs C9-1 and G10-1 to the MBE-phosphorylated tau in multi-cycle kinetics (MCK) consisting of seven different cycles, each cycle corresponding to an injection of increasing VHH concentration (**Figure S13**). MCK experiments provide all the kinetic parameters (K_D_ C9-1 = 11 nM and K_D_ G10-1 = 1 nM), but in addition, K_D_s were alternatively determined using steady-state analysis by reporting the maximum response of binding for each VHH concentration (**Figure 3b**). In this experimental setup, although the K_D_ values remained in the same nanomolar range, VHHs C9-1 and G10-1 presented higher K_D_ values. G10-1 still presented the highest affinity (K_D_ C9-1 = 40 nM and K_D_ G10-1 = 4.5 nM; **Figure 3a-b**). To strengthen these results, we additionally performed yeast display experiments. VHHs C9-1 and G10-1 were displayed on yeast using pYD1 construct and fused to a HaloTag for normalization (pYD1-Halo). They were next incubated with a range of concentrations of MBE-phosphorylated tau or tau. The fraction of antigen-binding positive cells was then measured by flow cytometry. Both VHHs C9-1 and G10-1 exhibited a detectable and strong binding signal across the tested concentration range of MBE-phosphorylated tau (45 and 21% of maximal fraction bound, respectively), with estimated EC_50_ of 96 ± 7 nM and 146 ± 9 nM, respectively (**Figure 3c**). In comparison, the VHHs exhibited a signal that remain close to the background level (8 and 6% of maximal fraction bound, respectively) when using the non-phosphorylated tau as analyte. While we observed binding of the VHHs to non-phosphorylated tau using NMR, we demonstrated thanks to SPR and yeast display that this binding occurred at very low affinity and that VHHs preferentially interact with MBE-phosphorylated tau. In conclusion, together NMR and SPR experiments showed that the TauN-P VHHs selectively bind to MBE-phosphorylated tau, involving the pS46-pT50 epitope in the binding process.

**Figure 3:**
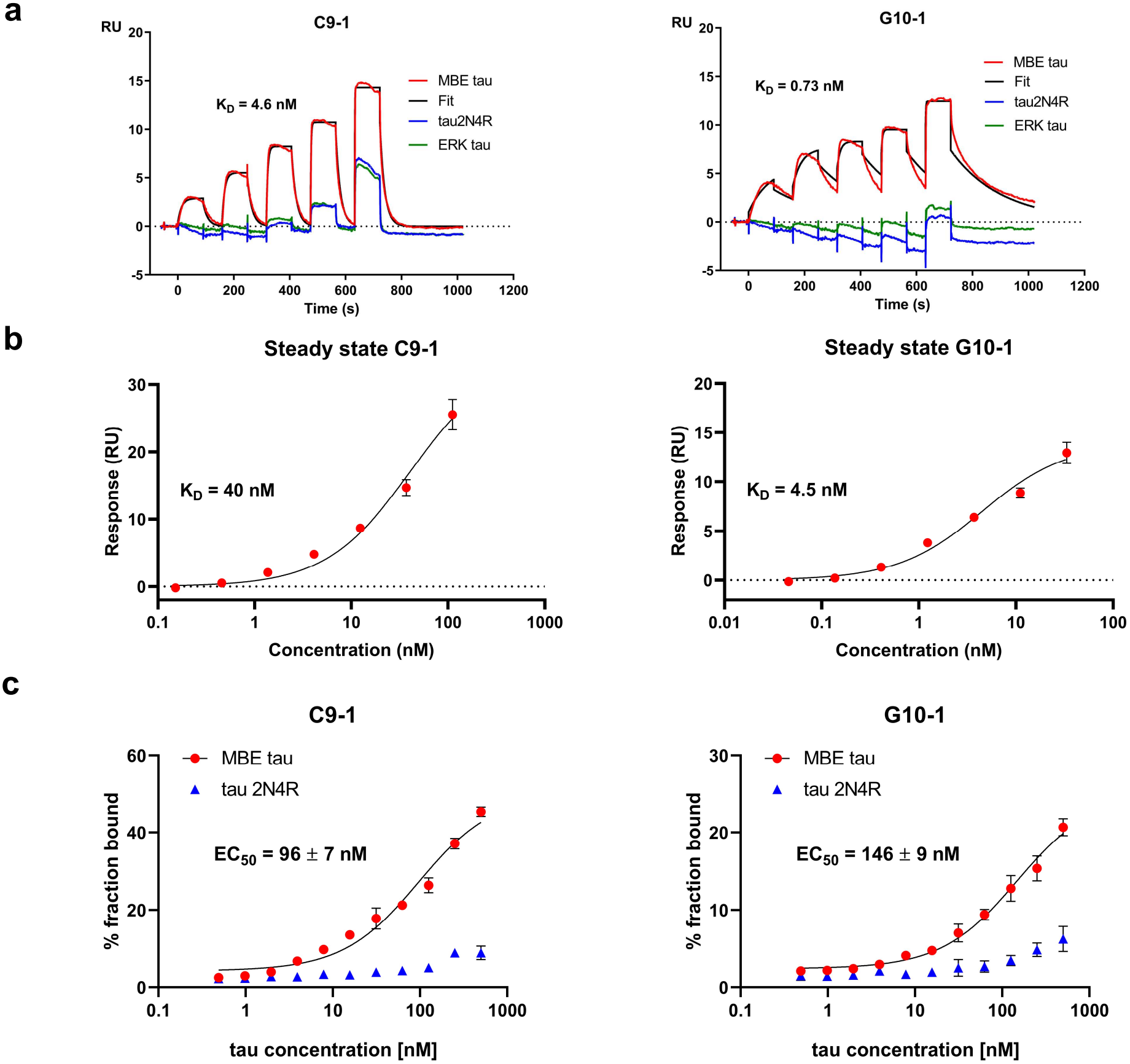
VHHs C9-1 and G10-1 bind preferentially to tau phosphorylated by mouse brain extract. **a.** Sensorgrams (reference-subtracted data) of single-cycle kinetics (SCK) analysis performed on immobilized biotinylated MBE-phosphorylated tau (red curve), unphosphorylated tau (blue curve), and ERK-phosphorylated tau (green curve), with five injections of increasing concentrations of VHH. The sensorgrams are representative of two independent experiments. The K_D_ values against MBE-phosphorylated tau are included in the sensorgrams. Black lines correspond to the fitted curves, when applicable. The red, blue, and green lines correspond to the measurements. **b.** The maximum response (RU) was plotted and represented as a concentration-response curve for each concentration in multi-cycle kinetics (MCK) performed on immobilized biotinylated MBE-phosphorylated tau, with injections of increasing concentrations of VHH C9-1 or VHH G10-1. The black lines correspond to the fitted curves and the red dots correspond to the mean of the maximum response (in RU). Error bars represent standard deviation. The K_D_ values extracted from these data were obtained using the steady-state fitting model and are presented as mean values from two independent experiments. **Figure S13** shows these experiments. **c.** Yeast display experiments confirmed the selective binding of VHHs C9-1 and G10-1 to MBE-phosphorylated tau. Binding of C9-1 and G10-1 to MBE-phosphorylated tau (MBE tau, red curve) or non-phosphorylated tau (tau2N4R, blue curve) was assessed by yeast surface display (pYD1-Halo format). This is shown as a percentage of antigen-binding-positive cells across a range of tau concentrations (n = 3 biological replicates per clone).

**Table 1:** Affinity parameters (k_on_, k_off_, and K_D_) measured in single-cycle kinetics (SCK) for each VHH and MBE-phosphorylated tau, non-phosphorylated tau (tau2N4R) and ERK-phosphorylated tau. ND: not determined because of low binding response. **Figure S12** shows SCK experiments for TauN-P VHHs.

| **VHH** | **k<sub>on</sub> (M<sup>-1</sup>.s<sup>-1</sup>)\*10<sup>+2</sup>** |  |  | **k<sub>off</sub> (s<sup>-1</sup>)\*10<sup>-3</sup>** |  |  | **K<sub>D</sub> (nM)** |  |  |
|  | **MBE tau** | **tau2N4R** | **ERK tau** | **MBE tau** | **tau2N4R** | **ERK tau** | **MBE tau** | **tau2N4R** | **ERK tau** |
|---|---|---|---|---|---|---|---|---|---|
| C3-1 | 2468 ± 31 | 918 ± 30 | 1971 ± 61 | 2.21 ± 0.03 | 2.20 ± 0.04 | 3.20 ± 0.06 | 9 ± 0.2 | 24 ± 1 | 16 ± 1 |
| C9-1 | 130084 ± 1673 | ND | ND | 59.5 ± 0.8 | ND | ND | 4.6 ± 0.1 | ND | ND |
| D10-1 | 274 ± 18 | ND | ND | 3.62 ± 0.16 | ND | ND | 132 ± 10 | ND | ND |
| E5-1 | 37800 ± 977 | ND | ND | 240 ± 6 | ND | ND | 63.5 ± 2.3 | ND | ND |
| F9-1 | 73.8 ± 2 | ND | ND | 1.79 ± 0.02 | ND | ND | 244 ± 7 | ND | ND |
| F10-1 | 177 ± 9 | ND | ND | 3.6 ± 0.1 | ND | ND | 204 ± 12 | ND | ND |
| F11-2 | ND | ND | ND | ND | ND | ND | ND | ND | ND |
| G10-1 | 75463 ± 1182 | ND | ND | 5.50 ± 0.06 | ND | ND | 0.73 ± 0.01 | ND | ND |

### Functionalization of the TauN-P VHHs into minibodies increases their avidity to phosphorylated tau

Next, we tested the ability of the TauN-P VHHs to bind to hyperphosphorylated tau in mouse brains. We used brain sections from THY-tau22 transgenic mice (Schindowski et al., 2006), which express a human tau transgene with G272V and P301S mutations, resulting in the development of a robust tauopathy by six months of age. This tauopathy is characterized by paired helical filaments, which can be detected in the hippocampus using a range of antibodies that bind to hyperphosphorylated tau. One such antibody is anti-tau pS422 (Troquier et al., 2012). Since VHHs cannot be easily detected with a secondary antibody due to their lack of an Fc fragment, we used a c-Myc fusion at the C-terminus of the TauN-P VHHs to detect VHH binding. We found that neurons marked by the anti-pS422 antibody were also detected by VHH G10-1, while we did not detect a signal corresponding to the pS422 labeling for VHH C9-1 and E5-1 (**Figure 4a**). This is consistent with the relatively fast dissociation kinetics measured by SPR for the VHHs and with G10-1 displaying the slowest k_off_ of the series (**Table 1** and **Figures 3a and S12**). This indicated the limitation of using some VHHs as probes for detecting and tracking phosphorylated tau by techniques such as Western blotting and immunohistochemistry (IHC). To increase the dissociation time, we therefore converted the three lead TauN-P VHHs into minibodies (Mbs).

**Figure 4:**
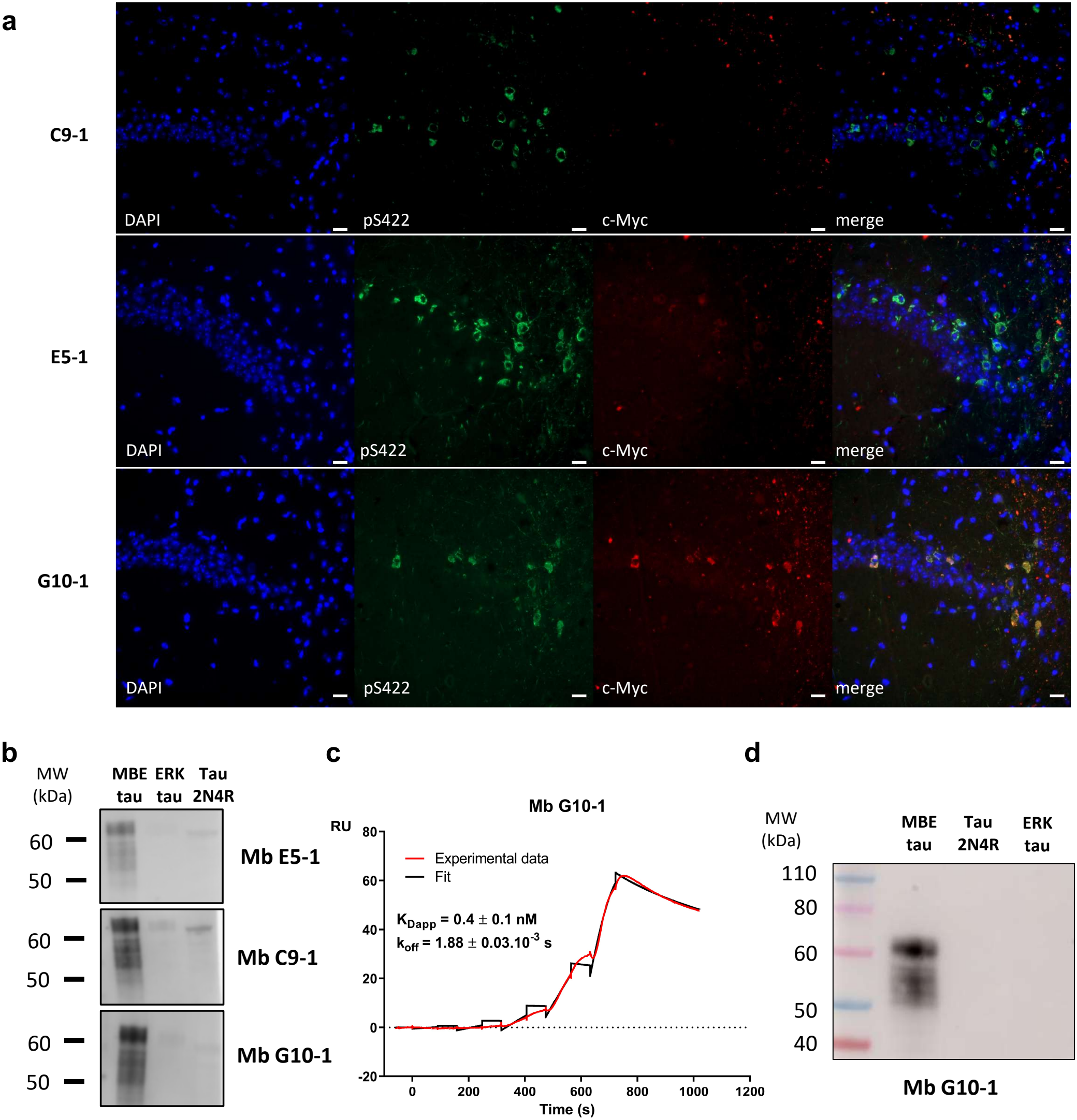
TauN-P VHHs functionalization into minibodies improves their binding properties. **a.** Representative immunofluorescence images showing the c-Myc signal (red) from the VHHs C9-1, E5-1, and G10-1; the pS422 signal (green); and the corresponding merged images in the THY-tau22 mouse hippocampi. Scale bars: 20 μm, objective 40X. **b.** Recognition of recombinant tau species by TauN-P Mbs. Western blot analysis was performed with the Mbs E5-1, C9-1, and G10-1 in cell supernatant to detect MBE-phosphorylated tau (MBE tau), ERK-phosphorylated tau (ERK tau), and the unphosphorylated tau (tau2N4R). Molecular weight markers are indicated on the left. **c.** Sensorgram (reference-subtracted data) of single-cycle kinetics (SCK) analysis performed on immobilized biotinylated tau and MBE-phosphorylated tau, with five injections of increasing concentrations of the purified Mb G10-1. The apparent K_D_ and k_off_ values are included in the sensorgram. The black line corresponds to the fitted curve, and the red line corresponds to the measurements. **d.** Detection by Western blot of recombinant MBE-phosphorylated tau, ERK-phosphorylated tau and tau (tau2N4R) using purified Mb G10-1.

We fused the VHHs with the Fc domain of mouse IgG2a (VHH-Fc)_2_, enabling the use of a conventional anti-IgG secondary antibody for detection (Moutel et al., 2009). Due to the dimerization of the Fc fragment, Mbs are bifunctional binders, which increases the signal-to-noise ratio via an avidity mechanism mediated by multivalent binding (Hu et al., 2022; Laroche et al., 2022). The TauN-P Mbs were produced in Expi293™ PRO cell supernatant and used as primary antibodies to detect different recombinant tau samples by Western blot. Two anti-tau antibodies were used as controls (**Figure S14**). We showed that the TauN-P Mbs E5-1, C9-1, and G10-1 selectively bind to MBE-phosphorylated tau, and do not bind to unphosphorylated tau or ERK-phosphorylated tau (**Figures 4b and S14**). As expected, given the presence of the epitope in both samples (**Figures S1 and S11**), anti-pS422 antibody binds to both the MBE- and ERK-phosphorylated tau (**Figure S14**). Next, we purified Mb G10-1 from the supernatant and used SPR to characterize its interaction with MBE-phosphorylated tau (**Figure 4c**). Mb G10-1 showed dissociation kinetics that were 2.9-fold slower than those of its VHH format (k_off_ = 1.88 × 10^-3^ s^-1^ and 5.50 × 10^-3^ s^-1^, respectively). We thus validated the use of the purified G10-1 Mb to bind MBE-phosphorylated tau in Western blots (**Figure 4d**). These experiments confirmed the limitations of using VHHs for immunodetection and validated advantages of the Mb format for the TauN-P series.

### Detection of hyperphosphorylated tau in transgenic mouse brains with TauN-P minibodies

To verify the presence of the epitope under pathological conditions, we evaluated the selectivity using mouse brains from both transgenic THY-tau mice (Leroy et al., 2007; Schindowski et al., 2006) and wild-type animals. THY-tau22 and THY-tau30 lines were used interchangeably in this study, as both carry the same Thy1.2-hTau 1N4R G272V/P301S transgene, which includes exon 2, and develop a comparable hippocampal tau pathology (Leroy et al., 2007; Schindowski et al., 2006). To control for the detection of hyperphosphorylated tau, we used an antibody that binds the pS422 epitope. pS422 immunoreactivity was easily detected in the CA1 region of the hippocampus of THY-tau30 mice (Leroy et al., 2007), but not in wild-type brain sections. It suggests that this site is not phosphorylated under non-pathological conditions or, that in the absence of tau fibrils, the diffuse signal was not observed (**Figure S15**). Similarly, the TauN-P Mbs presented a minimal signal in assays with wild-type brain sections (**Figure S15**). In addition, immunofluorescence analysis revealed a spatial correlation between signals detected by the TauN-P Mbs and by the anti-pS422 antibody in the brains of THY-tau30 mice. In the CA1 region of the hippocampus, the neurons showing fluorescence of E5-1, C9-1 and G10-1 overlapped with pS422-positive ones (**Figures 5a and S15**). Finally, the use of purified G10-1 Mb, which showed the best K_D_ of the TauN-P VHH series, showed also a pattern of neuron labeling similar to the anti-pS422 (**Figure 5b**).

**Figure 5.**
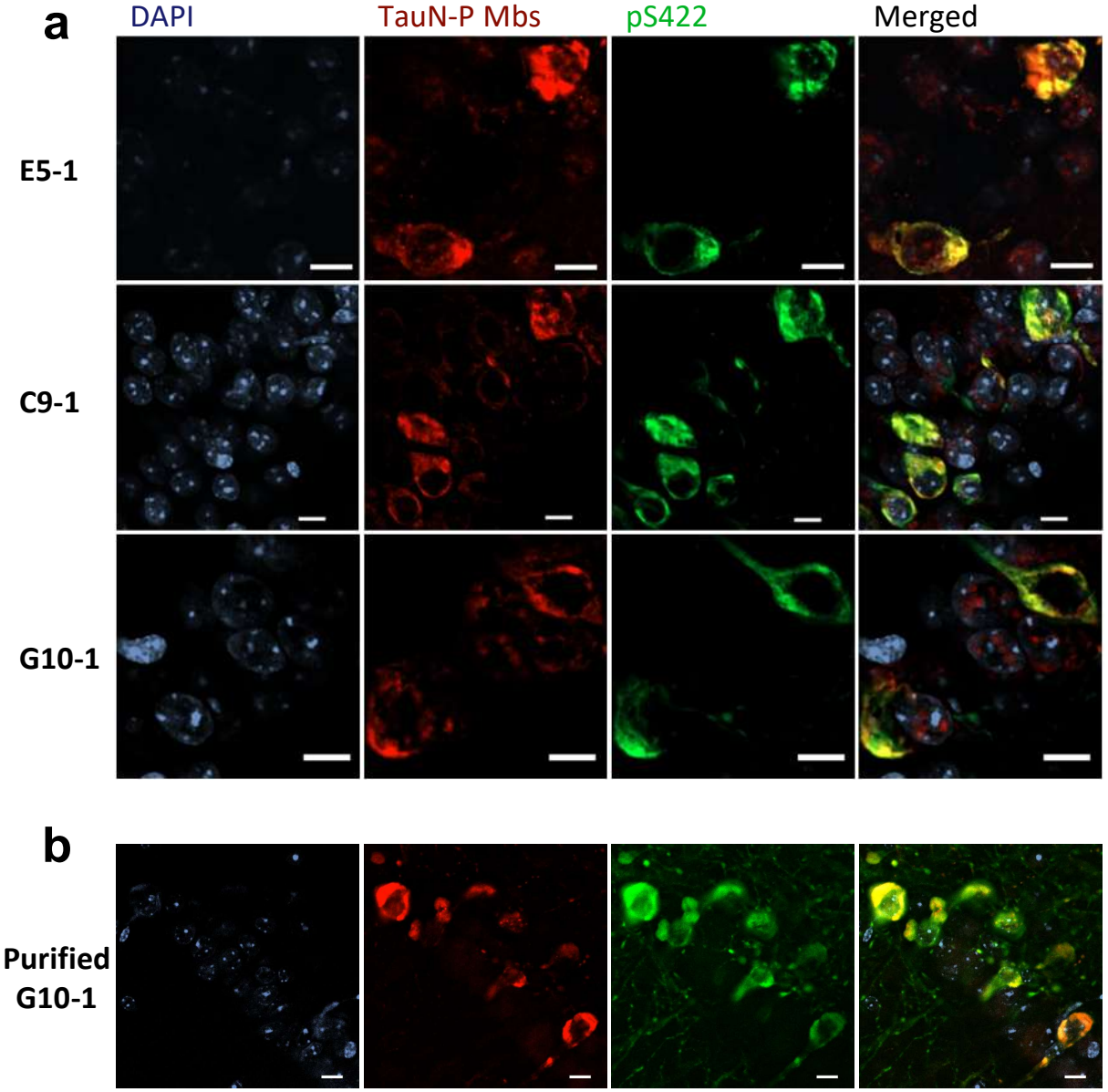
TauN-P VHHs functionalized into Mbs recognized phosphorylated tau from transgenic THY-tau22 and THY-tau30 mouse hippocampus brain tissues. **a.** Enlarged immunofluorescence images of selected regions of interest labeled with the TauN-P Mbs in red, and with the anti-pS422 antibody in green in THY-tau30 mouse hippocampi. Nuclei are labeled with DAPI. Corresponding merged images are shown. Scale bars: 10 μm, objective 20X. See also **Figure S15**. **b.** Representative immunofluorescence images showing labeling with the purified Mb G10-1 in red, and with the anti-pS422 antibody in green. Nuclei are labeled with DAPI (blue). Corresponding merged images are shown for wild type (WT) and THY-tau22 mouse hippocampi. Scale bars: 10 μm, objective 20X. See also **Figure S15**.

Thus, the TauN-P Mbs detect the accumulation of hyperphosphorylated tau in IHC experiments, consistent with the presence of their epitope in transgenic mouse brain under pathological conditions.

## Discussion

In this study, we developed and characterized a series of single-domain antibodies (VHHs) that selectively recognize an N-terminal tau epitope encompassing pS46-pT50 (TauN-P VHHs). Screening of a synthetic phage display library against tau phosphorylated by rat brain extract produced eight VHHs with distinct CDR sequences (**Figure 1**). Despite this divergence, the TauN-P VHH epitopes converged on the same N-terminal tau region. NMR detection of the epitope showed clear binding to an amino acid sequence containing the pS46-pT50 epitope (**Figure 2**). In contrast, there was no binding to ERK-phosphorylated tau, which lacks this epitope, except for C3-1 (**Table 1**). This indicates that the phosphorylation pattern generated by brain extract, which includes pS46 and pT50, is required for binding. Nevertheless, we were unable to detect binding using a pS46-pT50 tau peptide by SPR or yeast display. This suggests that binding may require the context of the full-length protein. There are several non-exclusive explanations that may account for this observation. First, the immobilization and display formats used here may be unfavorable for a short, highly acidic peptide. Second, the synthetic peptide may be too short to reconstitute the electrostatic environment encountered by the VHHs within the full-length protein. Third, the epitope may extend beyond the pS46-pT50 pair, involving additional phosphorylated residues present in the brain extract-phosphorylated protein. Nevertheless, VHH can bind to MBE-phosphorylated tau, with a reduced number of phosphorylated sites (six detected by NMR), including pS46 and pT50. This argues against the last explanation (**Figure S16**). The broadening of resonances outside the pS46-pT50 epitope sequence corresponds to acidic regions of the tau sequence. The peptide _97_IPEGTTAEEAGIGDTPS_113_, has indeed a net charge of -4 at physiological pH. The final phosphorylated tau C-terminal peptide of 45 amino acid residue, which includes three phosphorylations (pS396, pS404, pS422), has an isoelectric point of 2.4 at physiological pH. This suggests that the TauN-P VHHs, which have basic isoelectric points (average pI = 9.4), undergo additional nonspecific electrostatic binding (**Figures 2 and S9-S11**). Under NMR experimental conditions involving a low salt concentration (30 mM) and a high sample concentration (100 µM), this signal broadening may thus result from the sensitivity of NMR to nonspecific binding in the millimolar range.

Notably, all VHHs in the series have two conserved arginine residues at the N- and C-termini of their CDR3 loops (**Figure 1**). Due to the affinity of guanidinium groups for phosphate moieties, these arginine residues may interact with one or the two phosphate groups of the pS46–pT50 diphosphorylation (Woods & Ferré, 2005). Examples of epitope phosphate group coordination by an arginine residue in a CDR loop include the recognition of pS202 by the AT8 antibody (Malia et al., 2016) and of the pS396 residue by the C5.2 antibody (Chukwu et al., 2018). The AT8 antibody binds to both a pS202-pT205 tau peptide and a pS202-pT205-pS208 triple-phosphorylated tau peptide (Malia et al., 2016). In the TauN-P VHH series, we observed engagement with both pS46 and pT50 by NMR for VHHs G10-1, C9-1, E5-1, and F9-1 (**Figures 2 and S2-S4**). However, VHHs C3-1, F10-1 and D10-1 only bind the pS46 residue (**Figures S5-S7**). This suggests that pS46 may be the primary binding site, with some TauN-P VHHs also binding to pT50. A high-resolution structure of the TauN-P VHH–tau complex is necessary to confirm this hypothesis; however, we have not succeeded in crystallizing this complex, possibly due to the use of tau peptides.

Three of the TauN-P VHHs, VHHs E5-1, C9-1 and G10-1, displayed high affinity (K_D_ of 64 nM, 4.6 nM and 0.7 nM, respectively) as determined by SPR, and selectivity for tau containing pS46 and/or pT50 (**Table 1**, **Figure 3**). Among those three VHHs, G10-1 presented the lowest dissociation kinetics, which may explain its ability to bind to MBE-phosphorylated tau in a monomeric VHH probe format in IHC experiments (**Figure 4a**). They did not bind unphosphorylated tau or ERK-phosphorylated tau, which lacks this epitope. The selectivity was further confirmed by yeast display, in which VHHs C9-1 and G10-1 showed strong binding to MBE-phosphorylated tau and a background-level binding to non-phosphorylated tau. These results suggest that the electrostatic interactions observed by NMR do not significantly contribute to the binding affinity under the SPR experimental conditions (150 mM NaCl). It is important to note that the phosphorylated tau used in the experiments was produced *in vitro* using either mouse brain extract or co-expression of tau with the ERK kinase in bacteria. These methods produce a tau protein with heterogeneous phosphorylation, wherein not all phospho-sites are fully modified, in a manner similar to that observed in endogenous tau. Nevertheless, NMR spectroscopy enabled us to define the phosphorylation pattern for each batch, ensuring control over the presence, or the absence, of the pS46-pT50 tau epitope (**Figures S1, S11, and S16**).

The EC_50_ values obtained by yeast display are one to two orders of magnitude higher than the SPR K_D_ values. This offset is expected if only a subpopulation of tau molecules carrying the epitope are competent for binding. In SPR, the detection of the VHH binding signal depends on the level of immobilized phosphorylated tau. For 1:1 binding and assuming that the immobilized tau contains 100% of the epitope, we would expect a maximal response of around 240 RU when reaching saturation (VHH ∼14 kDa / tau ∼46 kDa). The maximum responses obtained with VHHs G10-1 and C9-1 are 10 and 30 RU, respectively (**Figure 3b**). This suggests that, under our experimental conditions, ∼5-15% of the immobilized tau should contain the epitope. This is also consistent with the maximum bound fractions observed by yeast display (45% and 21%). While this does not affect the determination of kinetic parameters using SPR, it does affect the calculation of EC_50_ values.

Because the VHH format showed relatively fast dissociation kinetics that limited its use in IHC, we functionalized the three lead VHHs into minibodies (VHH-Fc)_2_. The resulting bivalent format increased avidity, with Mb G10-1 showing a 2.9-fold slower k_off_ than its VHH counterpart (**Figure 4c**). We used THY-tau mice that display abnormal tau phosphorylation in the CA1 region of hippocampus, starting from 6 months of age (Leroy et al., 2007; Schindowski et al., 2006). The hyperphosphorylation progressively develops over time, as observed by IHC and Western blotting with the anti-pS422 antibody (Bussière et al., 1999; Lam et al., 2021; Troquier et al., 2012). The minibody format enabled robust detection of hyperphosphorylated tau in brain sections from transgenic THY-tau30 mice, with labeling of the same neurons as pS422 antibodies (**Figure 5**). These results establish the TauN-P Mbs as efficient probes for immunodetection and are consistent with the presence of their epitope within hyperphosphorylated tau species *in situ*.

Compared to well-established anti-phospho-tau tools, such as the antibodies AT8 (Malia et al., 2016) and AT100 (Zheng-Fischhöfer et al., 1998), which bind to phosphorylation sites in the tau proline-rich region, as well as the fluid biomarker pT217 (Teunissen et al., 2025), the TauN-P VHH probes target the N-terminal region of tau, which has been studied less extensively. However, there are several elements that suggest its potential as a biomarker and therapeutic target. The S46 and T50 residues are located in the N1 region of tau. This region is absent in the 0N3R and 0N4R tau isoforms. This makes the TauN-P VHH series isoform-specific. The most significant difference between murine and human tau is found at the N-terminal end of the protein, with T50 absent from murine tau, which may explain the absence of tau detection signal in wild-type mice using these VHHs. The TauN-P VHH-derived probes thus complement existing IgG-based reagents, especially with regard to their epitope.

The large potential for progressive combinatorial phosphorylation provides an opportunity to define biomarkers of the disease progression (Vanparys et al., 2026). This progression of hyperphosphorylation is linked in part to kinase activation, but other mechanisms seem at play. For instance, the phosphorylation in the N-terminus of tau at T50, T69, and T181 has been described to influence the phosphorylation of other epitopes by a kinase-dependent mechanism (Stefanoska et al., 2022). Regarding the kinases involved, p38 mitogen-activated protein kinase (MAPK) directly targets T50 (Stefanoska et al., 2022). All p38 isoforms phosphorylate T50 *in vitro* and *in vivo* in SH-SY5Y cells under osmotic stress conditions, primarily by the delta isoform (Feijoo et al., 2005). Phosphorylation of recombinant tau with individual recombinant kinases reconstituted the pS46-pT50 proline-directed epitope with CK1δ kinase (Hanger et al., 2007), GSK3β kinase (Godemann et al., 1999; Hanger et al., 2007; Illenberger et al., 1998) or MAPK (Illenberger et al., 1998), and by rat and mouse brain extracts (Qi et al., 2016). T50 phosphorylation regulates axonal transport (Stefanoska et al., 2022) and stimulates microtubule assembly *in vitro* and in HEK cells (Feijoo et al., 2005). The pS46 epitope is found in the cerebrospinal fluid (CSF) of healthy individuals and those with AD (Xia et al., 2021), which supports its relevance as a CSF-accessible biomarker, while phosphorylation at S46 decreases at advanced pathological stages (Vanparys et al., 2026).

In conclusion, we present a collection of highly selective TauN-P VHHs and minibodies that target the understudied pS46-pT50 tau epitope. These results expand the existing anti-phospho-tau toolkit, allowing for exploration of the role of N-terminal tau phosphorylation in tau physiopathology. Additionally, they provide insight into the phosphorylation-dependent recognition of a motif within an intrinsically disordered protein.

## Materials and Methods

### Production, purification, and phosphorylation of tau2N4R

#### Production of tau2N4R (tau)

Tau2N4R cDNA in pET15b (Ampicillin resistance) recombinant T7 lac expression plasmids were transformed into *Escherichia coli* BL21 (DE3) bacterial cells. A small-scale culture was then grown in LB medium at 37°C. To produce recombinant ^15^N-tau2N4R, the small-scale culture was added to one liter of a modified M9 labeling medium containing 1× MEM vitamin mix (Sigma-Aldrich), 4 g of glucose, 1 g of ^15^N-NH_4_Cl (Sigma-Aldrich), 0.5 g of ^15^N-enriched Isogro growth powder (Sigma-Aldrich), 0.1 mM CaCl_2_, and 2 mM MgSO_4_. To produce unlabeled tau2N4R, the small-scale culture was added to one liter of LB medium at 37°C. Detailed procedures for tau2N4R production and purification are available (Danis et al., 2016; Moreira et al., 2021).

#### Production of tau2N4R phosphorylated by ERK2 kinase (ERK-phosphorylated tau)

Tau2N4R cDNA in pET15b (Ampicillin resistance) and ERK2/MEK1 kinase cDNA in pCOLA (Kanamycin resistance) recombinant T7 lac expression plasmids were co-transformed into *E. coli* BL21 (DE3) bacterial cells. A small-scale culture was then grown in LB medium at 37°C. To produce phosphorylated ^15^N-tau2N4R, the small-scale culture was added to one liter of the modified M9 labeling medium. To produce unlabeled tau2N4R, the small-scale culture was added to one liter of LB medium at 37°C. Protein production was induced with 0.5 mM isopropyl-β-D-thiogalactopyranoside when the culture reached an optical density of 0.8 at 600 nm. The cells were lysed in a solution of 50 mM sodium phosphate [NaPi] pH 6.5, 2.5 mM ethylenediaminetetraacetic acid (EDTA), containing a complete protease inhibitor cocktail (Sigma-Aldrich). The tau proteins were first purified by heating the bacterial extract for 15 minutes at 75°C. After centrifugation, the resulting supernatant was then passed through a cation exchange chromatography resin (Hitrap SP Sepharose FF, 5 ml, Cytiva), which was equilibrated with 50 mM [NaPi] at pH 6.5. The tau proteins were eluted with a NaCl gradient. The tau proteins were buffer-exchanged with 50 mM ammonium bicarbonate using a Hiload 16/60 desalting column (Cytiva) before lyophilization.

#### In vitro phosphorylation of tau2N4R protein using mouse brain extract (MBE-phosphorylated tau)

Mouse brain extract was prepared by homogenizing several entire brains in homogenizing buffer (one brain per mL) 10 mM Tris-Cl, pH 7.4, 5 mM ethylene glycol-bis(β-aminoethyl ether)-N,N,N′,N′-tetraacetic acid (EGTA), 2 mM dithiothreitol (DTT), 1 µM okadaic acid (Sigma-Aldrich) complemented with a protease inhibitor mixture (Roche Applied Science). Ultracentrifugation was next performed at 100,000 g for 1 h at 4 °C. 1.5 mg of ^15^N-labeled or unlabeled recombinant tau2N4R was dissolved at 0.5 mg/mL in 3 mL of phosphorylation buffer (40 mM Hepes-KOH, pH 7.3, 2 mM MgCl_2_, 5 mM EGTA, 2 mM DTT, 2 mM ATP, 1 µM okadaic acid (Sigma)), and complemented with a protease inhibitor mixture (Roche Applied Science). The phosphorylation reaction was performed at 37 °C for 24 h with 500 µL of brain extract supernatant per 1.5 mg of tau. Enzymatic incubation was terminated by heating the reaction mixture for 15 min at 75 °C followed by centrifugation. The phosphorylation mixture was buffer-exchanged against 50 mM ammonium bicarbonate before lyophilization. The samples were prepared by solubilizing the lyophilized powder into the desired buffer.

### Selection and Screening of the VHHs Directed against tau protein

The NaLli-H1 VHH library (Moutel et al., 2016) was screened against recombinant biotinylated, and in vitro phosphorylated tau by rat brain extract (Qi et al., 2017). The phosphorylated tau and unphosphorylated tau proteins were biotinylated using EZ-Link Sulfo-NHS-Biotin (Thermo Fisher Scientific). The biotinylated phosphorylated tau protein was then bound to streptavidin-coated Dynabeads M-280 (Invitrogen) at gradually decreasing concentration with each round of selection (100 nM, 50 nM and 10 nM). Counter-selection was performed with unphosphorylated tau at 10 nM before each round, using the same beads. The second step of cross-validation was a non-absorbed phage enzyme-linked immunosorbent assay performed using avidin plates and 5 µg/ml of biotinylated tau antigen.

### Production and purification of TauN-P VHHs

The VHHs were produced using a pET22b plasmid, which confers Ampicillin resistance, containing a recombinant sequence that encodes a pelB leader sequence, a six-histidine tag (6-His tag), a tobacco etch virus (TEV) protease cleavage site, and the desired VHH (Mortelecque et al., 2024). The VHHs-c-Myc were produced using a pHEN2 plasmid, which confers Ampicillin resistance, containing a recombinant sequence that encodes a pelB leader sequence, the desired VHH and a 6-His tag, followed by three c-Myc tag (Dupré et al., 2019). Recombinant *E. coli* cells produced periplasmic proteins after induction with 1 mM isopropyl-β-D-thiogalactopyranoside in terrific broth medium. Production continued for four hours at 28°C or overnight at 16°C, after which cells were pelleted by centrifugation. The pellet was then resuspended in a solution of 200 mM Tris-HCl, 500 mM sucrose, 0.5 mM EDTA at pH 8. The solution was incubated on ice for 30 minutes. The resuspended pellet was then diluted four times, and complete protease inhibitor was added (Roche). Incubation continued on ice for another 30 minutes. After centrifugation, the supernatant corresponding to the periplasmic extract was recovered. The VHHs were purified by immobilized-metal affinity chromatography (IMAC) (HisTrap HP, 1 mL, Cytiva). The VHHs were then dialyzed against 50 mM Tris at pH 8, 50 mM NaCl, and cleaved with His-tagged TEV protease when produced using pET22b plasmid. A second IMAC step removed the TEV protease and the cleaved 6-His tag, and the VHHs were recovered in the flow-through. When needed, size exclusion chromatography (HiLoad 16/60 Superdex 75, prep grade, Cytiva) was carried out in a phosphate buffer solution containing 50 mM sodium phosphate buffer [NaPi] at pH 6.7, 30 mM NaCl, 2.5 mM EDTA, and 1 mM DTT. The VHHs were then concentrated and flash-frozen for further use.

### Production and purification of the VHH-Derived Minibodies

To express the minibodies, the coding sequences of VHH E5-1, C9-1, and G10-1 were inserted into the pFuse plasmid that confers Zeocin antibiotic resistance. The production of minibodies, which are bifunctional VHHs fused at their C-termini to the Fc fragment of mouse IgG2a containing 10-His tag (Moutel et al., 2009), was achieved using either the Human embryonic kidney adherent cells (HEK293T, ATCC CRL-3216) or Expi293™ PRO suspension cells (Thermo Fisher Scientific).

#### Production with HEK293T

HEK293T cells were maintained in Dulbecco’s Modified Eagle Medium (DMEM; Thermo Fisher Scientific) supplemented with 10% (v/v) fetal bovine serum (FBS) and 100 U/mL penicillin–streptomycin at 37°C in a humidified atmosphere with 5% CO₂. Cells were seeded at 1 × 10^6^ cells in T75 flasks 48 h before transfection. At approximately 80% confluency, cells were transfected with the plasmid DNA (1.5 μg of plasmid per mL of culture volume), using Lipofectamine 2000 (Thermo Fisher Scientific) according to the manufacturer’s protocol and harvested at 72 h post-transfection. The supernatant was filtrated using a 0.2-μm syringe filter (Fisher Scientific) and frozen at -20°C for further use.

#### Production with Expi293™ PRO

Briefly, 30 mL of cell culture at a density of 5 × 10^6^ cells/mL were transfected with the corresponding pFuse-Mb plasmid (1 μg of plasmid per mL of culture volume), following the manufacturer’s procedure. Twenty-four hours post-transfection, 80 μL of Expi293™ PRO Feed and 6 μL of Expi293™ PRO Enhancer were added per mL of the culture (Thermo Fisher Scientific). Seventy-two hours post-transfection, the cell culture supernatant was recovered and centrifuged at 20,000 g for 20 min at 4°C. The supernatant was filtrated using a 0.45-μm syringe filter (Fisher Scientific) and frozen at -20°C for future use.

The presence of Mbs in the supernatant was confirmed by Western blot using an anti-mouse IgG antibody (Jackson ImmunoResearch).

#### Mb G10-1 purification

Mb G10-1 was produced on a larger scale of 120 mL of cell culture, following the Expi293™ PRO protocol. Mb G10-1 was then purified by IMAC (HisTrap HP, 1 mL, Cytiva), in a phosphate buffer solution containing 50 mM [NaPi] at pH 7.4, 150 mM NaCl, and 10 mM imidazole. The Mb was eluted with an isocratic solution containing the same [NaPi] buffer with 500 mM imidazole. Then, the Mb was dialyzed against a solution containing 50 mM [NaPi] at pH 7.4, and 150 mM NaCl. It was concentrated and flash-frozen for future use.

### Nuclear magnetic resonance (NMR) spectroscopy experiments

The analysis of the ^15^N-tau and ^15^N-phosphorylated tau interacting with the VHHs was performed at 293K using a Bruker Avance Neo 900 (21 Tesla) MHz spectrometer equipped with an inverse cryogenic probe. Trimethylsilyl propionate was used as the internal proton reference. Lyophilized ^15^N-tau or ^15^N-phosphorylated tau was dissolved at 100 μM in an NMR buffer solution (50 mM [NaPi] at pH 6.7, 30 mM NaCl, 2.5 mM EDTA, 1 mM DTT) containing 5% D_2_O. Alternatively, it was resuspended directly with a VHH solution, in the same buffer, to reach a final concentration of 100 μM. Two hundred microliters of each mixture in 3-mm tubes was sufficient to obtain the 2D ^1^H, ^15^N heteronuclear single quantum coherence (HSQC) spectra with 32 scans. The Bruker pulse program hsqcetfpfgpsi2 was used, with 32 scans and a relaxation delay of 1s. The ^1^H, ^15^N HSQC spectra were acquired with 3072 and 512 complex points in the direct (^1^H) and indirect (^15^N) dimensions, for spectral windows of 12.6 ppm (11,538.5 Hz) and 25 ppm (2,280.8 Hz), in the ^1^H and ^15^N dimensions, respectively. The data were processed with Bruker Topspin 4.4.0 (https://www.bruker.com/en/products-and-solutions/mr/nmr-software/topspin.html). Zero-filling was applied to reach a final matrix size of 4K × 1K points (^1^H × ^15^N), together with linear prediction in the ^15^N dimension. The spectra were analyzed with POKY (poky.clas.ucdenver.edu) (Lee et al., 2021). The spectra were rendered with NMRglue, and the intensity plots were created with Matplotlib (Helmus & Jaroniec, 2013; Hunter, 2007).

### Surface plasmon resonance (SPR) characterization of the interactions between tau, the VHHs and the Mb G10-1

Affinity measurements were performed using a Biacore T200 optical biosensor instrument (Cytiva). The recombinant tau2N4R, ERK-phosphorylated tau, and MBE-phosphorylated tau proteins were biotinylated using a 3-fold molar excess of NHS-biotin conjugates (Thermo Fisher Scientific) for two hours at 4 °C. The reactions were then quenched with 10 mM Tris-HCl at pH 7.4. Residual NHS-biotin was removed by performing two consecutive buffer exchanges using a spin desalting column (Zeba, Thermo Fisher Scientific). Capture of each biotinylated tau protein was performed on streptavidin sensor chips (Cytiva) in HEPES buffered saline with EDTA and surfactant P20 (HBS-EP+ buffer, Cytiva) until the total amount of captured protein reached 800 RU. A free flow cell was used as a reference to assess nonspecific binding and to allow for background correction. VHHs and Mb G10-1 were injected sequentially at increasing concentrations ranging from 0.1 nM to 1 μM in a single-cycle at a flow rate of 30 µL/min. One 1 M NaCl wash was performed for regeneration between each VHH injection. Single-cycle kinetic analysis was performed to determine the association k_on_ and dissociation k_off_ rate constants, as well as the dissociation equilibrium constant K_D_, by curve fitting of the sensorgrams using the 1:1 Langmuir interaction model in BIAevaluation software 2.0 (Cytiva) (Karlsson et al., 2006). For the additional characterization of VHHs C9-1 and G10-1, seven consecutive and increasing half-log concentrations of the VHHs were sequentially injected at a flow rate of 30 µL/min in a multi-cycle process. Regeneration consisted of one wash with 1 M NaCl between each VHH injection. Multi-cycle kinetic analysis was performed to determine the dissociation equilibrium constant K_D_, by curve fitting of the sensorgrams using the 1:1 Langmuir interaction model in BIAevaluation software 2.0 (Cytiva). K_D_ determination was also obtained in steady state analysis, by plotting the individual maximum response value for each VHH concentration. Equilibrium data were fitted to a binding model using GraphPad Prism software’s non-linear regression analysis (one binding site, specific).

### Yeast display and flow cytometry-based binding analysis

The apparent affinities of the VHH clones C9-1 and G10-1 were determined by yeast surface display with the *Saccharomyces cerevisiae* EBY100 strain. The VHH cDNAs were introduced into the display vector pYD1-Halo by gap repair. This modified vector is derived from pCTCON2 (Chao et al., 2006) and retains the *AGA2* anchor and Gal4-inducible system. It is configured similarly to previous descriptions (Uchański et al., 2019), except it encodes a HaloTag instead of an acyl carrier protein. In the resulting construct, the VHH is followed by Aga2p and by HaloTag (pHTC, Promega) in an N- to C-terminal orientation. Since the vector carries the *TRP1* auxotrophic marker, the transformed cells were selected on a synthetic dropout medium lacking tryptophan (DO-W).

Three independent transformant clones per VHH were precultured for six hours at 30 °C in DO-W medium containing 1% glycerol, 1% lactate, and 0.05% glucose. The cultures were then diluted to an OD_600_ of 0.05 in the same medium, which was supplemented with galactose to a final concentration of 2%, and induced overnight at 30 °C with agitation. Following induction, the cells were harvested and resuspended in PBS supplemented with 2% bovine serum albumin (BSA) to an OD_600_ of 4 (approximately 4 × 10 cells/mL). Surface display of the VHHs was verified by flow cytometry using 40 nM of HaloTag Alexa Fluor 488 ligand (Promega). Antigen binding was assessed by flow cytometry using twofold serial dilutions (12 concentrations per clone) of biotinylated tau or phosphorylated tau. The proteins were biotinylated with NHS-LC-LC-biotin and detected with tetravalent streptavidin conjugated to Alexa Fluor 488 (ThermoFisher). The concentration ranges were 1000 nM to 0.49 nM for C9-1 and 500 nM to 0.24 nM for G10-1. The cells were incubated with the antigen dilutions at a 1:1 ratio (v/v) for 1.5 hours at 30 °C with agitation. After incubation, the cells were washed, and resuspended in PBS containing 2% BSA prior to analysis on a NovoCyte flow cytometer (Agilent Technologies). The binding data were fitted by nonlinear least-squares regression and the sigmoidal dose-response model in GraphPad Prism 10. Affinities are reported as apparent EC_50_ values.

### Western Blot Analysis

Different samples containing 300 or 100 ng (supernatant or purified Mbs as primary antibody) of recombinant proteins were loaded onto a 4-12% NuPAGE Bis-Tris gel (Thermo Fisher Scientific). They were then transferred onto a 0.45-µm nitrocellulose membrane, using the NuPAGE system (Thermo Fisher Scientific). The membranes were then incubated in TNT buffer (Tris 15 mM, pH 8; NaCl 140 mM; 0.05% Tween) with a 5% non-fat dry milk blocking solution for 45 min at room temperature. The membranes were next incubated overnight at 4 °C with an anti-pS422 antibody (1:1000 dilution, murine, homemade, clone 2H9) or an anti-tau C-terminal antibody (1:1000 dilution, murine, homemade, J14-31). Then, a 1:10 dilution of the supernatants containing TauN-P Mbs E5-1, C9-1 or G10-1, or a 1:2000 dilution of the purified Mb G10-1 (0.65 mg/mL) was applied. The membranes were then washed and incubated for 45 min with the appropriate secondary antibody: horseradish peroxidase-conjugated anti-mouse antibody (1:20,000 dilution, Vector Laboratories). The signal was visualized using enhanced chemiluminescence or enhanced chemiluminescence prime Western blotting detection reagents (GE Healthcare).

### Immunohistochemistry with VHHs G10-1, C9-1 and E5-1

For immunofluorescence, brain sections from six-month-old THY-tau22 mice were selected (Leroy et al., 2007). The brains were post-fixed for seven days in 4% paraformaldehyde. For paraffin sections, the brains were embedded in paraffin and 7 µm slices were cut using a Leica microtome. The slices were deparaffinized and unmasked using a citrate buffer solution (3.75 mM acid citrate and 2.5 mM disodium phosphate, pH 6) for 10 minutes in a pressure cooker. Next, the slices were incubated in Mouse-on-Mouse Buffer (MKB2213, Vector Laboratories) at a dilution of 1:100 for 1 hour at room temperature. The slices were then incubated with c-Myc-tagged VHH at a final concentration of 160 nM overnight at 4 °C in PBS containing 0.2% Triton X-100. The slices were then incubated with an anti-c-Myc antibody (1:1000; Thermo Fisher; MA980) and an anti-pS422 tau antibody (1:1000; rabbit; 44-764G Invitrogen) in PBS containing 0.2% Triton X-100 overnight at 4 °C. Labeling was detected using a secondary antibody conjugated with Alexa 568 (anti-mouse, 1:1000; A11004, Invitrogen) and an antibody conjugated with Alexa 488 (anti-rabbit, 1:1000; A11008, Invitrogen) for 1 hour at room temperature. The tissue autofluorescence background was decreased using a 5-minute bath of 70% ethanol, followed by a 5-minute incubation in autofluorescence eliminator (Millipore; 2160), and a final 1-minute bath in 70% ethanol. The slices were cover-slipped with mounting medium supplemented with 4’,6-diamidino-2-phenylindole (DAPI, H1200, Vector Laboratories) to stain the nuclei. Images were acquired using a 40x objective on a Zeiss Axio Imager microscope.

### Immunohistochemistry with the TauN-P VHH-derived Minibodies

Both THY-tau30 and THY-tau22 transgenic mice have the same transgene *Thy1.2-hTau 1N4R G272V/P301S,* which contains exon 2 corresponding to amino-acid residues 45 to 73 of tau2N4R (Leroy et al., 2007; Schindowski et al., 2006). Floating sagittal sections from the hippocampus region of THY-tau transgenic and wild-type mice were washed three times for 10 minutes in PBS containing 0.3% Triton X-100 (PBS-0.3% Triton X-100). Then, the sections were blocked with Mouse-on-Mouse Buffer (MKB2213, Vector Laboratories) at a dilution of 1:100 in PBS. The sections were washed again with PBS-0.3% Triton X-100 and incubated overnight at 4 °C with the Expi293™ PRO supernatant (1:2 dilution) or HEK293T cell supernatant (1:2 dilution or undiluted) in PBS-0.2% Triton X-100 containing either a Mb or an anti-pS422 tau antibody (1:1000 dilution; rabbit; homemade). One experiment was performed with the purified G10-1 Mb diluted to 1:500 from a solution of 0.65 mg/mL. The sections were then washed repeatedly with PBS-0.2% Triton X-100, then incubated with diluted Alexa Fluor 488 nm (anti-rabbit, 1:1000, A11008, Invitrogen) and Alexa Fluor 568 nm (anti-mouse, 1:1000, A11004, Invitrogen) antibodies for 1 hour at room temperature to reveal the anti-pS422tau and TauN-P Mb labeling, respectively. The brain sections were then washed again with PBS-0.2% Triton X-100, counterstained with 300 nM DAPI, and then washed and mounted on glass microscopy slides. The tissue autofluorescence background was decreased using a 5-min bath in 70% ethanol, followed by a 5-min incubation in Autofluorescence Eliminator (Millipore; 2160), and a final 1-min bath in 70% ethanol. The slices were cover-slipped with mounting medium (Vectashield, Eurobio). An experiment with the purified G10-1 Mb was performed once using a sample from a 10-month-old THY-tau22 mouse. Experiments with Mbs from bulk cell suspension supernatants, either from HEK293T or Expi293™ PRO cell, were performed using samples from six 10-month-old THY-tau30 mice (three males and three females) and six 10-month-old wild-type mice (all females). Mb E5-1 was assayed in all six THY-tau30 samples, Mb C9-1 in four samples (from three males and one female), and Mb G10-1 in one sample (from a male). An equivalent number of wild-type samples was used for each Mb. At least two sections were observed per animal and per condition. Fluorescence images were obtained using a LSM 980 Zeiss AiryScan2 IR confocal microscope with a 20X objective and Zeiss Black software.

### Ethics/Animal-Use statements

All animal procedures were conducted in accordance with European guidelines on the protection of animals used for scientific purposes (Directive 2010/63/EU) and approved by the French Ministry of Research (APAFIS #43474-2023050714441306 v6). Experiments were performed at the accredited animal facility of the Lille Neuroscience & Cognition Research Center under specific pathogen-free conditions. Mice were housed in groups of five per cage in a temperature-controlled environment (20-24°C), maintained on a 12 h light/dark cycle with ad libitum access to food and water. All efforts were made to minimize animal suffering and reduce the number of animals used. Accordingly, the brain sections used in this study are issued from control experiments of other previous studies (e.g. injected with empty viral particles).

## Acknowledgments

We thank the BICel platform of US 41 - UAR 2014 - PLBS for the microscopy data acquisition. The NMR facilities were funded by the Conseil Régional du Nord, the CNRS, the Institut Pasteur de Lille, the European Union, the French Ministry of Research and the University of Lille. We gratefully acknowledge the financial support from the IR INFRANALYTICS FR2054 CNRS for conducting the research. We are grateful to Dr D. Monte for sharing a plasmid resource. We acknowledge the use of the following AI tools: DeepL Pro for language editing, LeChat Vibe for text formatting, Google’s embedded Gemini for bibliographic reference searches and Claude Opus 5 for editorial review of the final manuscript. All AI-generated suggestions were reviewed, revised, and approved by the authors, who take full responsibility for the accuracy and integrity of the work.

## Author contributions

Investigation: EM, ED, MS, RC, JM, CF, MN, SL, LH, F-X C, CD Methodology: LB, IL Visualization: EM, RC, ED, CD Formal analysis: ED, CD Funding Acquisition: DB, J-C R, LB, IL Supervision: ED, RC, CD, J-C R, LB, IL Conceptualization: J-C R, LB, IL, CD Writing – Original Draft: IL, CD Writing – Review & Editing: All authors.

## Data availability

All data are shared in the manuscript and supporting information for publication. Additional information can be obtained from the corresponding authors upon reasonable request.

## References

Abskharon, R., Pan, H., Sawaya, M. R., Seidler, P. M., Olivares, E. J., Chen, Y., Murray, K. A., Zhang, J., Lantz, C., Bentzel, M., Boyer, D. R., Cascio, D., Nguyen, B. A., Hou, K., Cheng, X., Pardon, E., Williams, C. K., Nana, A. L., Vinters, H. V., … Eisenberg, D. S. (2023). Structure-based design of nanobodies that inhibit seeding of Alzheimer’s patient–extracted tau fibrils. Proceedings of the National Academy of Sciences, 120(41), e2300258120. 10.1073/pnas.2300258120

Bah, A., & Forman-Kay, J. D. (2016). Modulation of Intrinsically Disordered Protein Function by Post-translational Modifications. The Journal of Biological Chemistry, 291(13), 6696–6705. 10.1074/jbc.R115.695056

Barbier, P., Zejneli, O., Martinho, M., Lasorsa, A., Belle, V., Smet-Nocca, C., Tsvetkov, P. O., Devred, F., & Landrieu, I. (2019). Role of Tau as a Microtubule-Associated ProteinG: Structural and Functional Aspects. Frontiers in Aging Neuroscience, 11, 204. 10.3389/fnagi.2019.00204

Benn, J., Cheng, S., Keeling, S., Smith, A. E., Vaysburd, M. J., Böken, D., Miller, L. V. C., Katsinelos, T., Franco, C., Dupré, E., Danis, C., Landrieu, I., Buée, L., Klenerman, D., James, L. C., & McEwan, W. A. (2024). Aggregate-selective removal of pathological tau by clustering-activated degraders. Science, 385(6712), 1009–1016. 10.1126/science.adp5186

Biernat, J., Gustke, N., Drewes, G., Mandelkow, E. M., & Mandelkow, E. (1993). Phosphorylation of Ser262 strongly reduces binding of tau to microtubulesG: Distinction between PHF-like immunoreactivity and microtubule binding. Neuron, 11(1), 153–163.

Braak, H., & Braak, E. (1991). Neuropathological stageing of Alzheimer-related changes. Acta Neuropathologica, 82(4), 239–259. 10.1007/BF00308809

Bussière, T., Hof, P. R., Mailliot, C., Brown, C. D., Caillet-Boudin, M. L., Perl, D. P., Buée, L., & Delacourte, A. (1999). Phosphorylated serine422 on tau proteins is a pathological epitope found in several diseases with neurofibrillary degeneration. Acta Neuropathologica, 97(3), 221–230. 10.1007/s004010050978

Chao, G., Lau, W. L., Hackel, B. J., Sazinsky, S. L., Lippow, S. M., & Wittrup, K. D. (2006). Isolating and engineering human antibodies using yeast surface display. Nature Protocols, 1(2), 755–768. 10.1038/nprot.2006.94

Collin, L., Bohrmann, B., Göpfert, U., Oroszlan-Szovik, K., Ozmen, L., & Grüninger, F. (2014). Neuronal uptake of tau/pS422 antibody and reduced progression of tau pathology in a mouse model of Alzheimer’s disease. Brain, 137, 2834–2846. 10.1093/brain/awu213

Danis, C., Despres, C., Bessa, L. M., Malki, I., Merzougui, H., Huvent, I., Qi, H., Lippens, G., Cantrelle, F.-X., Schneider, R., Hanoulle, X., Smet-Nocca, C., & Landrieu, I. (2016). Nuclear Magnetic Resonance Spectroscopy for the Identification of Multiple Phosphorylations of Intrinsically Disordered Proteins. Journal of Visualized Experiments: JoVE, (118), 55001. 10.3791/55001

Danis, C., Dupré, E., Bouillet, T., Denéchaud, M., Lefebvre, C., Nguyen, M., Mortelecque, J., Cantrelle, F.-X., Rain, J.-C., Hanoulle, X., Colin, M., Buée, L., & Landrieu, I. (2025). Inhibition of tau neuronal internalization using anti-tau single domain antibodies. Nature Communications, 16(1), 3162. 10.1038/s41467-025-58383-4

Despres, C., Byrne, C., Qi, H., Cantrelle, F.-X., Huvent, I., Chambraud, B., Baulieu, E.-E., Jacquot, Y., Landrieu, I., Lippens, G., & Smet-Nocca, C. (2017). Identification of the Tau phosphorylation pattern that drives its aggregation. Proceedings of the National Academy of Sciences of the United States of America, 114(34), 9080–9085. 10.1073/pnas.1708448114

Dujardin, S., Bégard, S., Caillierez, R., Lachaud, C., Carrier, S., Lieger, S., Gonzalez, J. A., Deramecourt, V., Déglon, N., Maurage, C.-A., Frosch, M. P., Hyman, B. T., Colin, M., & Buée, L. (2018). Different tau species lead to heterogeneous tau pathology propagation and misfolding. Acta Neuropathologica Communications, 6(1), 132. 10.1186/s40478-018-0637-7

Dujardin, S., Commins, C., Lathuiliere, A., Beerepoot, P., Fernandes, A. R., Kamath, T. V., De Los Santos, M. B., Klickstein, N., Corjuc, D. L., Corjuc, B. T., Dooley, P. M., Viode, A., Oakley, D. H., Moore, B. D., Mullin, K., Jean-Gilles, D., Clark, R., Atchison, K., Moore, R., … Hyman, B. T. (2020). Tau molecular diversity contributes to clinical heterogeneity in Alzheimer’s disease. Nature Medicine, 26(8), 1256–1263. 10.1038/s41591-020-0938-9

Dupré, E., Danis, C., Arrial, A., Hanoulle, X., Homa, M., Cantrelle, F.-X., Merzougui, H., Colin, M., Rain, J.-C., Buée, L., & Landrieu, I. (2019). Single Domain Antibody Fragments as New Tools for the Detection of Neuronal Tau Protein in Cells and in Mice Studies. ACS Chemical Neuroscience, 10(9), 3997–4006. 10.1021/acschemneuro.9b00217

Feijoo, C., Campbell, D. G., Jakes, R., Goedert, M., & Cuenda, A. (2005). Evidence that phosphorylation of the microtubule-associated protein Tau by SAPK4/p38delta at Thr50 promotes microtubule assembly. J. Cell Sci., 118, 397–408. 10.1242/jcs.01655

Galpern, W. R., Triana-Baltzer, G., Li, L., Van Kolen, K., Timmers, M., Haeverans, K., Janssens, L., Kolb, H., Nandy, P., Aida, K., Shimizu, H., Mercken, M., & Sun, H. (2024). Phase 1 Studies of the Anti-Tau Monoclonal Antibody JNJ-63733657 in Healthy Participants and Participants with Alzheimer’s Disease. Journal of Prevention of Alzheimer’s Disease, 11(6), 1592–1603. 10.14283/jpad.2024.163

Godemann, R., Biernat, J., Mandelkow, E., & Mandelkow, E. M. (1999). Phosphorylation of tau protein by recombinant GSK-3betaG: Pronounced phosphorylation at select Ser/Thr-Pro motifs but no phosphorylation at Ser262 in the repeat domain. FEBS Lett., 454(1 2), 157–164. 10.1016/s0014-5793(99)00741-3

Goedert, M., Jakes, R., & Vanmechelen, E. (1995). Monoclonal antibody AT8 recognises tau protein phosphorylated at both serine 202 and threonine 205. Neuroscience Letters, 189(3), 167–169. 10.1016/0304-3940(95)11484-e

Grundke-Iqbal, I., Iqbal, K., Tung, Y. C., Quinlan, M., Wisniewski, H. M., & Binder, L. I. (1986). Abnormal phosphorylation of the microtubule-associated protein tau (tau) in Alzheimer cytoskeletal pathology. Proc. Natl. Acad. Sci. U.S.A., 83(13), 4913–4917. 10.1073/pnas.83.13.4913

Guo, T., Noble, W., & Hanger, D. P. (2017). Roles of tau protein in health and disease. Acta Neuropathol., 133(5), 665–704. 10.1007/s00401-017-1707-9

Hamers-Casterman, C., Atarhouch, T., Muyldermans, S., Robinson, G., Hamers, C., Songa, E. B., Bendahman, N., & Hamers, R. (1993). Naturally occurring antibodies devoid of light chains. Nature, 363(6428), 446–448. 10.1038/363446a0

Hanger, D. P., Byers, H. L., Wray, S., Leung, K.-Y., Saxton, M. J., Seereeram, A., Reynolds, C. H., Ward, M. A., & Anderton, B. H. (2007). Novel phosphorylation sites in tau from Alzheimer brain support a role for casein kinase 1 in disease pathogenesis. J. Biol. Chem., 282(32), 23645–23654. 10.1074/jbc.M703269200

Helmus, J. J., & Jaroniec, C. P. (2013). NmrglueG: An Open Source Python Package for the Analysis of Multidimensional NMR Data. Journal of biomolecular NMR, 55(4), 355–367. 10.1007/s10858-013-9718-x

Hu, G., Zhu, W., Liu, Y., Wang, Y., Zhang, Z., Zhu, S., Duan, W., Zhou, P., Fu, C., Li, F., & Huo, L. (2022). Development and comparison of three 89Zr-labeled anti-CLDN18.2 antibodies to noninvasively evaluate CLDN18.2 expression in gastric cancerG: A preclinical study. European Journal of Nuclear Medicine and Molecular Imaging, 49(8), 2634–2644. 10.1007/s00259-022-05739-3

Hunter, J. D. (2007). MatplotlibG: A 2D Graphics Environment. Computing in Science & Engineering, 9(3), 90–95. Computing in Science & Engineering. 10.1109/MCSE.2007.55

Illenberger, S., Zheng-Fischhöfer, Q., Preuss, U., Stamer, K., Baumann, K., Trinczek, B., Biernat, J., Godemann, R., Mandelkow, E. M., & Mandelkow, E. (1998). The endogenous and cell cycle-dependent phosphorylation of tau protein in living cellsG: Implications for Alzheimer’s disease. Mol. Biol. Cell, 9(6), 1495–1512. 10.1091/mbc.9.6.1495

Jiang, Y., Lin, Y., Krishnaswamy, S., Pan, R., Wu, Q., Sandusky-Beltran, L. A., Liu, M., Kuo, M.-H., Kong, X.-P., Congdon, E. E., & Sigurdsson, E. M. (2023). Single-domain antibody-based noninvasive in vivo imaging of α-synuclein or tau pathology. Science Advances, 9(19), eadf3775. 10.1126/sciadv.adf3775

Jiang, Y., Tetlow, A. M., Lin, Y., Ji, C., Ader, J., Laborc, K. F., Mar, A. C., Pan, R., Kong, X.-P., Congdon, E. E., & Sigurdsson, E. M. (2026). Autophagosome-targeting single-domain antibody clears tau in patient-derived neurons and improves motor function in tauopathy mice. Science Translational Medicine, 18(845), eaea4205. 10.1126/scitranslmed.aea4205

Karlsson, R., Katsamba, P. S., Nordin, H., Pol, E., & Myszka, D. G. (2006). Analyzing a kinetic titration series using affinity biosensors. Analytical Biochemistry, 349(1), 136–147. 10.1016/j.ab.2005.09.034

Kasen, A., Lövestam, S., Breton, L., Meyerdirk, L., McPhail, J. A., Piche, K., Louwrier, A., Capan, C. D., Lee, H., Scheres, S. H. W., & Henderson, M. X. (2025). Seed structure and phosphorylation in the fuzzy coat impact tau seeding competency. Nature Communications, 16(1), 9240. 10.1038/s41467-025-64312-2

Kumar, M., Schlaffner, C. N., Tang, S., Beuvink, M. A., Viode, A., Mair, W., Jha, M., Uncu, C., Wesseling, H., Wang, T., Oakley, D. H., Beerepoot, P., Xue, J., Connors, T. R., Davis, D. A., Frosch, M. P., Murray, M. E., Spina, S. E., Grinberg, L. T., … Steen, J. A. (2026). Molecular features of human pathological tau distinguish tauopathy-associated dementias. Cell, 189(3), 956–968.e13. 10.1016/j.cell.2025.12.036

Lam, S., Petit, F., Hérard, A.-S., Boluda, S., Eddarkaoui, S., Guillermier, M., Brain Bank Neuro-C. E. B. Neuropathology Network, Buée, L., Duyckaerts, C., Haïk, S., Picq, J.-L., & Dhenain, M. (2021). Transmission of amyloid-beta and tau pathologies is associated with cognitive impairments in a primate. Acta Neuropathologica Communications, 9(1), 165. 10.1186/s40478-021-01266-8

Laroche, A., Orsini Delgado, M. L., Chalopin, B., Cuniasse, P., Dubois, S., Sierocki, R., Gallais, F., Debroas, S., Bellanger, L., Simon, S., Maillère, B., & Nozach, H. (2022). Deep mutational engineering of broadly-neutralizing nanobodies accommodating SARS-CoV-1 and 2 antigenic drift. mAbs, 14(1), 2076775. 10.1080/19420862.2022.2076775

Lee, W., Rahimi, M., Lee, Y., & Chiu, A. (2021). POKYG: A software suite for multidimensional NMR and 3D structure calculation of biomolecules. Bioinformatics, 37(18), 3041–3042. 10.1093/bioinformatics/btab180

Leroy, K., Bretteville, A., Schindowski, K., Gilissen, E., Authelet, M., De Decker, R., Yilmaz, Z., Buée, L., & Brion, J.-P. (2007). Early Axonopathy Preceding Neurofibrillary Tangles in Mutant Tau Transgenic Mice. The American Journal of Pathology, 171(3), 976–992. 10.2353/ajpath.2007.070345

Li, T., Vandesquille, M., Koukouli, F., Dudeffant, C., Youssef, I., Lenormand, P., Ganneau, C., Maskos, U., Czech, C., Grueninger, F., Duyckaerts, C., Dhenain, M., Bay, S., Delatour, B., & Lafaye, P. (2016). Camelid single-domain antibodiesG: A versatile tool for in vivo imaging of extracellular and intracellular brain targets. Journal of Controlled Release: Official Journal of the Controlled Release Society, 243, 1–10. 10.1016/j.jconrel.2016.09.019

Lippens, G., Wieruszeski, J.-M., Leroy, A., Smet, C., Sillen, A., Buée, L., & Landrieu, I. (2004). Proline-directed random-coil chemical shift values as a tool for the NMR assignment of the tau phosphorylation sites. Chembiochem: A European Journal of Chemical Biology, 5(1), 73–78. 10.1002/cbic.200300763

Lövestam, S., Wagstaff, J. L., Katsinelos, T., Shi, J., Freund, S. M. V., Goedert, M., & Scheres, S. H. W. (2026). Twelve phosphomimetic mutations induce the assembly of recombinant full-length human tau into paired helical filaments. Elife, 14, RP104778. 10.7554/eLife.104778

Malia, T. J., Teplyakov, A., Ernst, R., Wu, S.-J., Lacy, E. R., Liu, X., Vandermeeren, M., Mercken, M., Luo, J., Sweet, R. W., & Gilliland, G. L. (2016). Epitope mapping and structural basis for the recognition of phosphorylated tau by the anti-tau antibody AT8. Proteins Struct. Funct. Bioinf., 84(4), 427–434. 10.1002/prot.24988

Marino, M., Zhou, L., Rincon, M. Y., Callaerts-Vegh, Z., Verhaert, J., Wahis, J., Creemers, E., Yshii, L., Wierda, K., Saito, T., Marneffe, C., Voytyuk, I., Wouters, Y., Dewilde, M., Duqué, S. I., Vincke, C., Levites, Y., Golde, T. E., Saido, T. C., … Holt, M. G. (2022). AAV-mediated delivery of an anti-BACE1 VHH alleviates pathology in an Alzheimer’s disease model. EMBO Molecular Medicine, 14(4), e09824. 10.15252/emmm.201809824

Mercken, M., Vandermeeren, M., Lübke, U., Six, J., Boons, J., Van de Voorde, A., Martin, J. J., & Gheuens, J. (1992). Monoclonal antibodies with selective specificity for Alzheimer Tau are directed against phosphatase-sensitive epitopes. Acta Neuropathol., 84(3), 265–272. 10.1007/BF00227819

Moreira, G. G., Cantrelle, F.-X., Quezada, A., Carvalho, F. S., Cristóvão, J. S., Sengupta, U., Puangmalai, N., Carapeto, A. P., Rodrigues, M. S., Cardoso, I., Fritz, G., Herrera, F., Kayed, R., Landrieu, I., & Gomes, C. M. (2021). Dynamic interactions and Ca2+-binding modulate the holdase-type chaperone activity of S100B preventing tau aggregation and seeding. Nature Communications, 12(1), 6292. 10.1038/s41467-021-26584-2

Morgado, I., Wieligmann, K., Bereza, M., Rönicke, R., Meinhardt, K., Annamalai, K., Baumann, M., Wacker, J., Hortschansky, P., Malešević, M., Parthier, C., Mawrin, C., Schiene-Fischer, C., Reymann, K. G., Stubbs, M. T., Balbach, J., Görlach, M., Horn, U., & Fändrich, M. (2012). Molecular basis of β-amyloid oligomer recognition with a conformational antibody fragment. Proceedings of the National Academy of Sciences of the United States of America, 109(31), 12503–12508. 10.1073/pnas.1206433109

Mortelecque, J., Zejneli, O., Bégard, S., Simões, M. C., ElHajjar, L., Nguyen, M., Cantrelle, F.-X., Hanoulle, X., Rain, J.-C., Colin, M., Gomes, C. M., Buée, L., Landrieu, I., Danis, C., & Dupré, E. (2024). A selection and optimization strategy for single-domain antibodies targeting the PHF6 linear peptide within the tau intrinsically disordered protein. Journal of Biological Chemistry, 300(4), 107163. 10.1016/j.jbc.2024.107163

Moutel, S., Bery, N., Bernard, V., Keller, L., Lemesre, E., de Marco, A., Ligat, L., Rain, J.-C., Favre, G., Olichon, A., & Perez, F. (2016). NaLi-H1G: A universal synthetic library of humanized nanobodies providing highly functional antibodies and intrabodies. eLife, 5, e16228. 10.7554/eLife.16228

Moutel, S., El Marjou, A., Vielemeyer, O., Nizak, C., Benaroch, P., Dübel, S., & Perez, F. (2009). A multi-Fc-species system for recombinant antibody production. BMC Biotechnology, 9, 14. 10.1186/1472-6750-9-14

Mukrasch, M. D., Bibow, S., Korukottu, J., Jeganathan, S., Biernat, J., Griesinger, C., Mandelkow, E., & Zweckstetter, M. (2009). Structural polymorphism of 441-residue tau at single residue resolution. PLoS Biology, 7(2), e34. 10.1371/journal.pbio.1000034

Nordbeck, A. J., Sharma, B., Garcia, C. A., & Tseng, J.-H. (2026). Post-translational modifications as a regulatory code for tau function in health and disease. Front. Dement., 5, 1834737. 10.3389/frdem.2026.1834737

Oosterlaken, M., Rogliardo, A., Lipina, T., Lafon, P.-A., Tsitokana, M. E., Keck, M., Cahuzac, H., Prieu-Sérandon, P., Diem, S., Derieux, C., Camberlin, C., Lafont, C., Meyer, D., Chames, P., Vandermoere, F., Marin, P., Prézeau, L., Servent, D., Salahpour, A., … Rondard, P. (2025). Nanobody therapy rescues behavioural deficits of NMDA receptor hypofunction. Nature, 645(8079), 262–270. 10.1038/s41586-025-09265-8

Price, T. M., Tucker, A. E., & Funk, K. E. (2026). Molecular and environmental drivers of tau post-translational modifications and tau pathology. Ageing Res. Rev., 120, 103223. 10.1016/j.arr.2026.103223

Qi, H., Despres, C., Prabakaran, S., Cantrelle, F.-X., Chambraud, B., Gunawardena, J., Lippens, G., Smet-Nocca, C., & Landrieu, I. (2017). The Study of Posttranslational Modifications of Tau Protein by Nuclear Magnetic Resonance SpectroscopyG: Phosphorylation of Tau Protein by ERK2 Recombinant Kinase and Rat Brain Extract, and Acetylation by Recombinant Creb-Binding Protein. Methods in Molecular Biology, 1523, 179 213. 10.1007/978-1-4939-6598-4_11

Qi, H., Prabakaran, S., Cantrelle, F.-X., Chambraud, B., Gunawardena, J., Lippens, G., & Landrieu, I. (2016). Characterization of Neuronal Tau Protein as a Target of Extracellular Signal-regulated Kinase. The Journal of Biological Chemistry, 291(14), 7742–7753. 10.1074/jbc.M115.700914

Schindowski, K., Bretteville, A., Leroy, K., Bégard, S., Brion, J.-P., Hamdane, M., & Buée, L. (2006). Alzheimer’s disease-like tau neuropathology leads to memory deficits and loss of functional synapses in a novel mutated tau transgenic mouse without any motor deficits. The American Journal of Pathology, 169(2), 599–616. 10.2353/ajpath.2006.060002

Sengupta, A., Kabat, J., Novak, M., Wu, Q., Grundke-Iqbal, I., & Iqbal, K. (1998). Phosphorylation of tau at both Thr 231 and Ser 262 is required for maximal inhibition of its binding to microtubules. Archives of Biochemistry and Biophysics, 357(2), 299–309. 10.1006/abbi.1998.0813

Sol, O., Mermoud, J., Hallikainen, M., Kurl, S., Rinne, J., Dautzenberg, P., Vijverberg, E. G. B., Mummery, C., Börjesson-Hanson, A., Jonsson, M., Ritchie, C., Pennington, C., Vukicevic, M., Gollwitzer, E., Fiorini, E., Hickman, D. T., Hliva, V., Gray, J., Gerasymchuk, V., … Scheltens, P. (2025). Safety and immunogenicity of two Tau-targeting active immunotherapies, ACI-35.030 and JACI-35.054, in participants with early Alzheimer’s diseaseG: A phase 1b/2a, multicentre, double-blind, randomised, placebo-controlled study. EBioMedicine, 120, 105940. 10.1016/j.ebiom.2025.105940

Stefanoska, K., Gajwani, M., Tan, A. R. P., Ahel, H. I., Asih, P. R., Volkerling, A., Poljak, A., & Ittner, A. (2022). Alzheimer’s diseaseG: Ablating single master site abolishes tau hyperphosphorylation. Sci. Adv., 8(27), eabl8809. 10.1126/sciadv.abl8809

Teunissen, C. E., Kolster, R., Triana-Baltzer, G., Janelidze, S., Zetterberg, H., & Kolb, H. C. (2025). Plasma p-tau immunoassays in clinical research for Alzheimer’s disease. Alzheimers. Dement., 21(1), e14397. 10.1002/alz.14397

Troquier, L., Caillierez, R., Burnouf, S., Fernandez-Gomez, F. J., Grosjean, M.-E., Zommer, N., Sergeant, N., Schraen-Maschke, S., Blum, D., & Buee, L. (2012). Targeting phospho-Ser422 by active Tau Immunotherapy in the THYTau22 mouse modelG: A suitable therapeutic approach. Curr. Alzheimer Res., 9(4), 397–405. 10.2174/156720512800492503

Uchański, T., Zögg, T., Yin, J., Yuan, D., Wohlkönig, A., Fischer, B., Rosenbaum, D. M., Kobilka, B. K., Pardon, E., & Steyaert, J. (2019). An improved yeast surface display platform for the screening of nanobody immune libraries. Scientific Reports, 9(1), 382. 10.1038/s41598-018-37212-3

Vanparys, A. A. T., Balty, C., Johanns, M., Kyalu Ngoie Zola, N., Herinckx, G., Calsteren, M. V., Suelves, N., Woodard, J. L., Vertommen, D., Kienlen-Campard, P., & Hanseeuw, B. J. (2026). Stage-dependent tau post-translational modifications map the spatiotemporal progression of Alzheimer’s disease. bioRxiv, 2026.04.10.717615. 10.64898/2026.04.10.717615

Weingarten, M. D., Lockwood, A. H., Hwo, S. Y., & Kirschner, M. W. (1975). A protein factor essential for microtubule assembly. Proceedings of the National Academy of Sciences of the United States of America, 72(5), 1858–1862.

Wesseling, H., Mair, W., Kumar, M., Schlaffner, C. N., Tang, S., Beerepoot, P., Fatou, B., Guise, A. J., Cheng, L., Takeda, S., Muntel, J., Rotunno, M. S., Dujardin, S., Davies, P., Kosik, K. S., Miller, B. L., Berretta, S., Hedreen, J. C., Grinberg, L. T., … Steen, J. A. (2020). Tau PTM Profiles Identify Patient Heterogeneity and Stages of Alzheimer’s Disease. Cell, 183(6), 1699–1713.e13. 10.1016/j.cell.2020.10.029

Woods, A. S., & Ferré, S. (2005). Amazing stability of the arginine-phosphate electrostatic interaction. J. Proteome Res., 4(4), 1397–1402. 10.1021/pr050077s

Wright, P. E., & Dyson, H. J. (2015). Intrinsically disordered proteins in cellular signalling and regulation. Nature Reviews. Molecular Cell Biology, 16(1), 18–29. 10.1038/nrm3920

Xia, Y., Prokop, S., & Giasson, B. I. (2021). « Don’t Phos Over Tau »G: Recent developments in clinical biomarkers and therapies targeting tau phosphorylation in Alzheimer’s disease and other tauopathies. Molecular Neurodegeneration, 16(1), 37. 10.1186/s13024-021-00460-5

Zheng-Fischhöfer, Q., Biernat, J., Mandelkow, E. M., Illenberger, S., Godemann, R., & Mandelkow, E. (1998). Sequential phosphorylation of Tau by glycogen synthase kinase-3beta and protein kinase A at Thr212 and Ser214 generates the Alzheimer-specific epitope of antibody AT100 and requires a paired-helical-filament-like conformation. European Journal of Biochemistry, 252(3), 542–552. 10.1046/j.1432-1327.1998.2520542.x

