## Supporting Information for "Phosphorylation-dependent recognition of an N-terminal tau motif by single-domain antibodies"

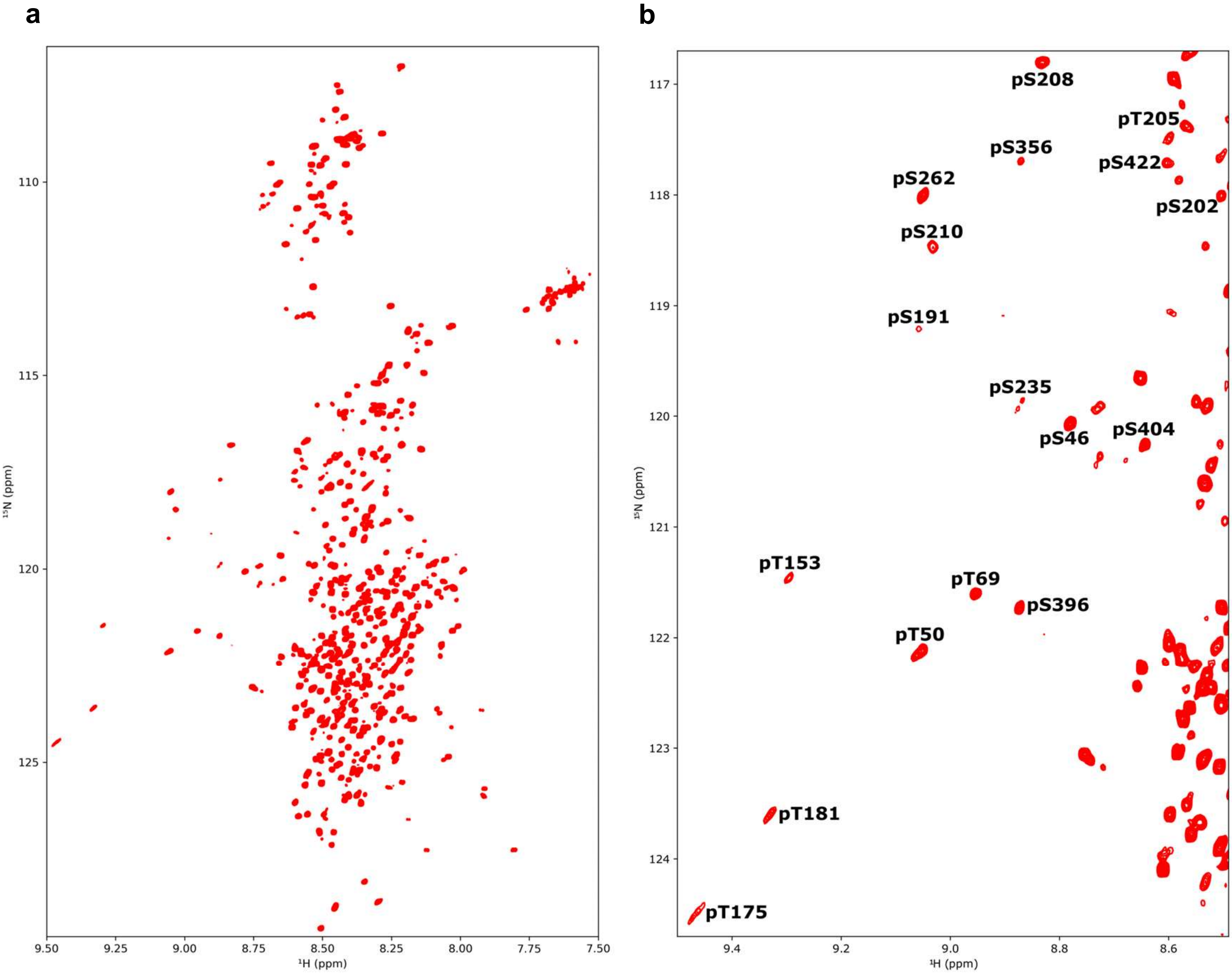


**Figure S1: tau2N4R phosphorylated *in vitro* by mouse brain extract (batch 1) as seen by NMR 2D HSQC spectra.**

Two-dimensional $^{1}H$, $^{15}N$ HSQC full spectra (**a**) and details (**b**) of free full-length tau2N4R phosphorylated *in vitro* by mouse brain extract (MBE-phosphorylated tau). The enlarged region contains the resonances corresponding to the different phosphorylated tau residues and their assignment to specific residues in the tau sequence.

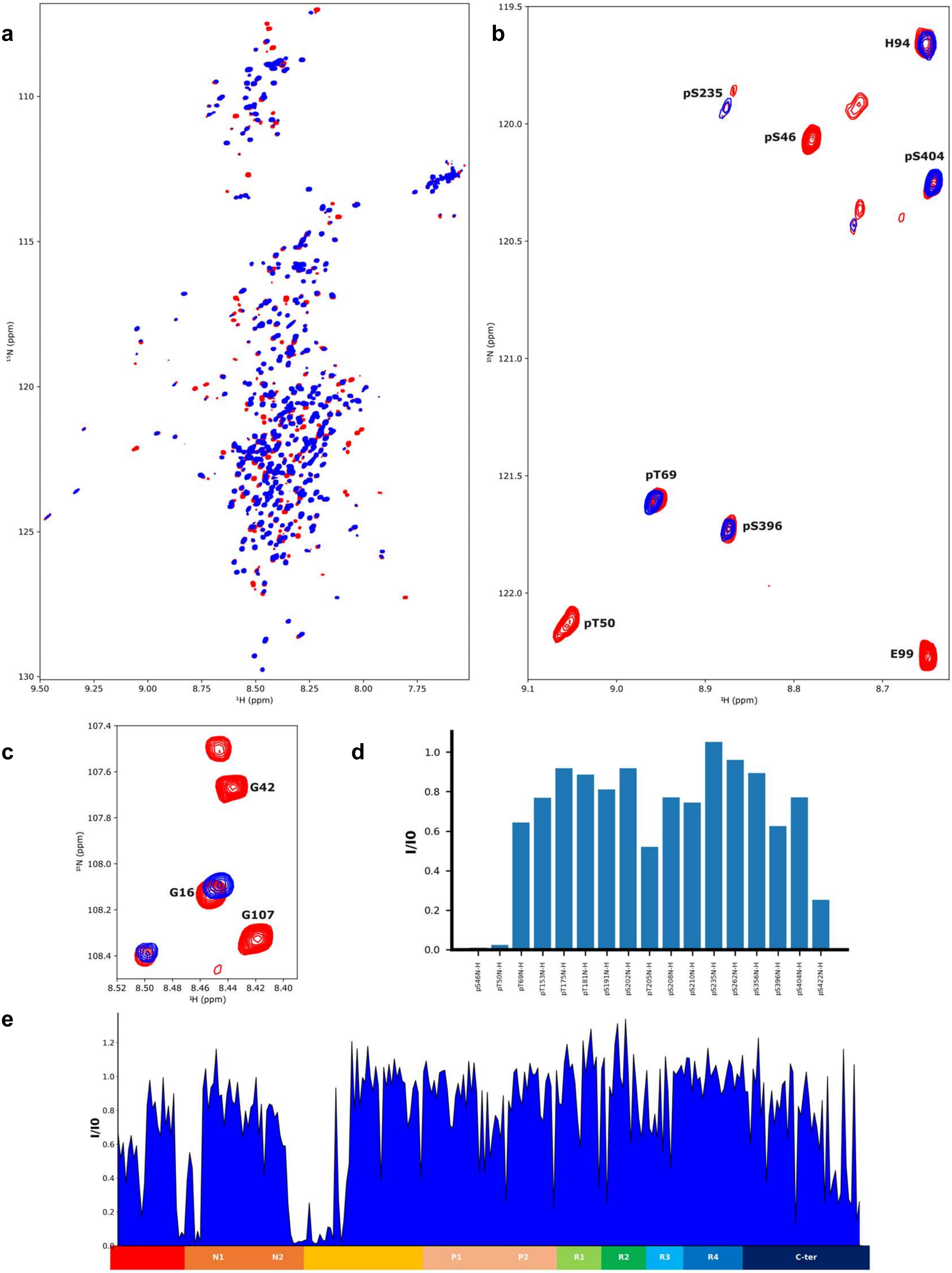


**Figure S2: 2D HSQC NMR experiments of MBE-phosphorylated tau in the presence of VHH C9-1**

**a**. Overlay of two-dimensional $^{1}H$, $^{15}N$ HSQC full spectra and (**b-c**) details of $^{15}N$-MBE-phosphorylated tau, in red and $^{15}N$-MBE-phosphorylated tau mixed with unlabeled VHH C9-1, in blue. The spectrum of $^{15}N$-MBE-phosphorylated tau in the presence of VHH C9-1 showed that resonances corresponding to N-terminal region were broadened beyond detection compared to the control spectrum. **d**. Normalized NMR intensities (I/I0) along the phosphorylated tau residues. **e**. Normalized NMR intensities (I/I0) along the tau residues. I0 and I correspond to the resonance intensity when tau is free in solution or mixed with an equimolar amount of VHH C9-1 (I), respectively.

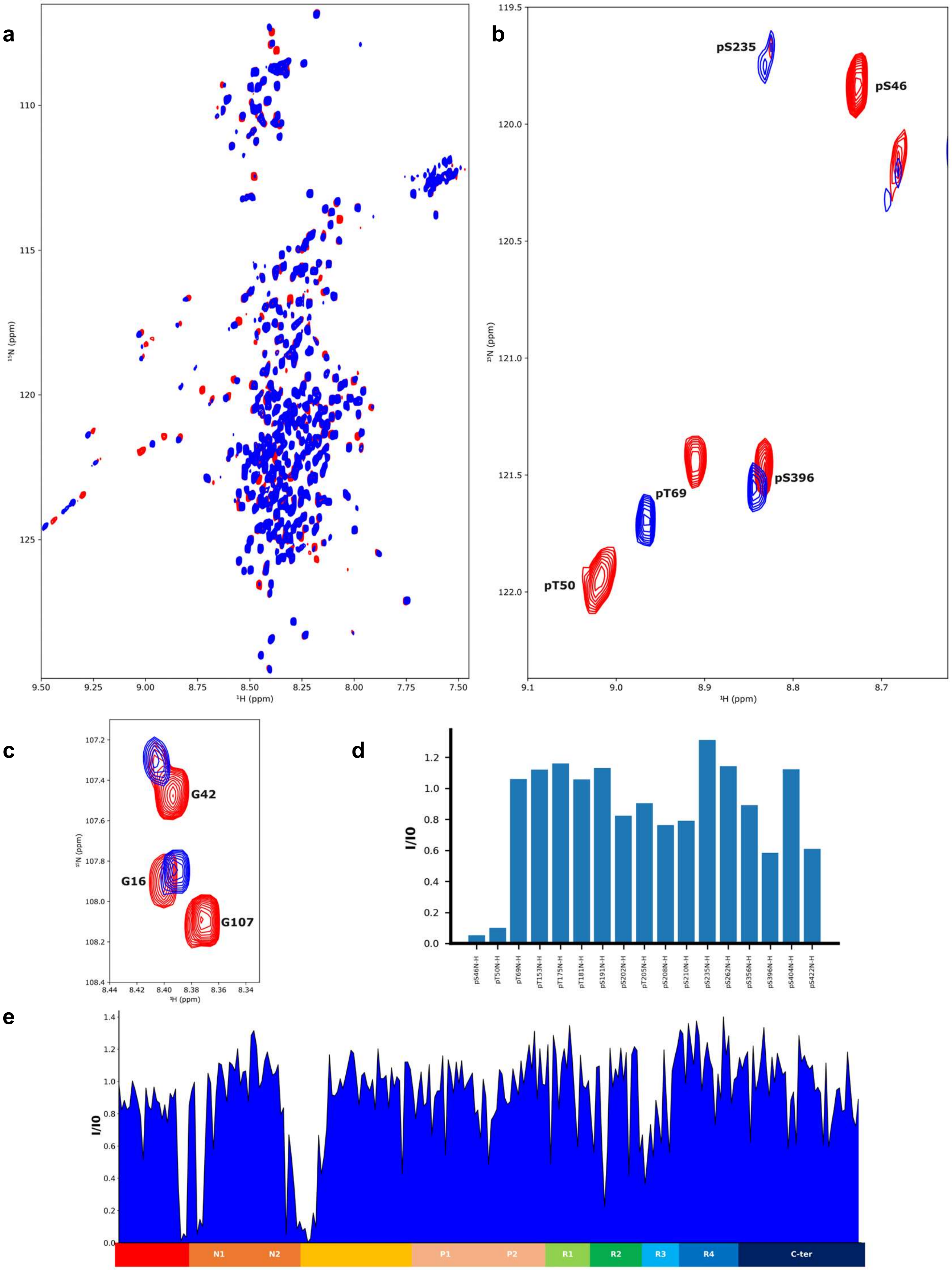


**Figure S3: 2D HSQC NMR experiments of MBE-phosphorylated tau in the presence of VHH E5-1**

**a**. Overlay of two-dimensional $^{1}H$, $^{15}N$ HSQC full spectra and (**b-c**) details of $^{15}N$-MBE-phosphorylated tau (in red) and $^{15}N$-MBE-phosphorylated tau mixed with unlabeled VHH E5-1 (in blue). The spectrum of $^{15}N$-MBE-phosphorylated tau in the presence of VHH E5-1 showed that resonances corresponding to residues in the N-terminal region were broadened beyond detection compared to the control spectrum. **d**. Normalized NMR intensities (I/I0) for phosphorylated tau residues **e**. Normalized NMR intensities (I/I0) along the tau sequence. I0 and I correspond to the resonance intensity when tau is free in solution or mixed with an equimolar amount of VHH E5-1 (I), respectively.

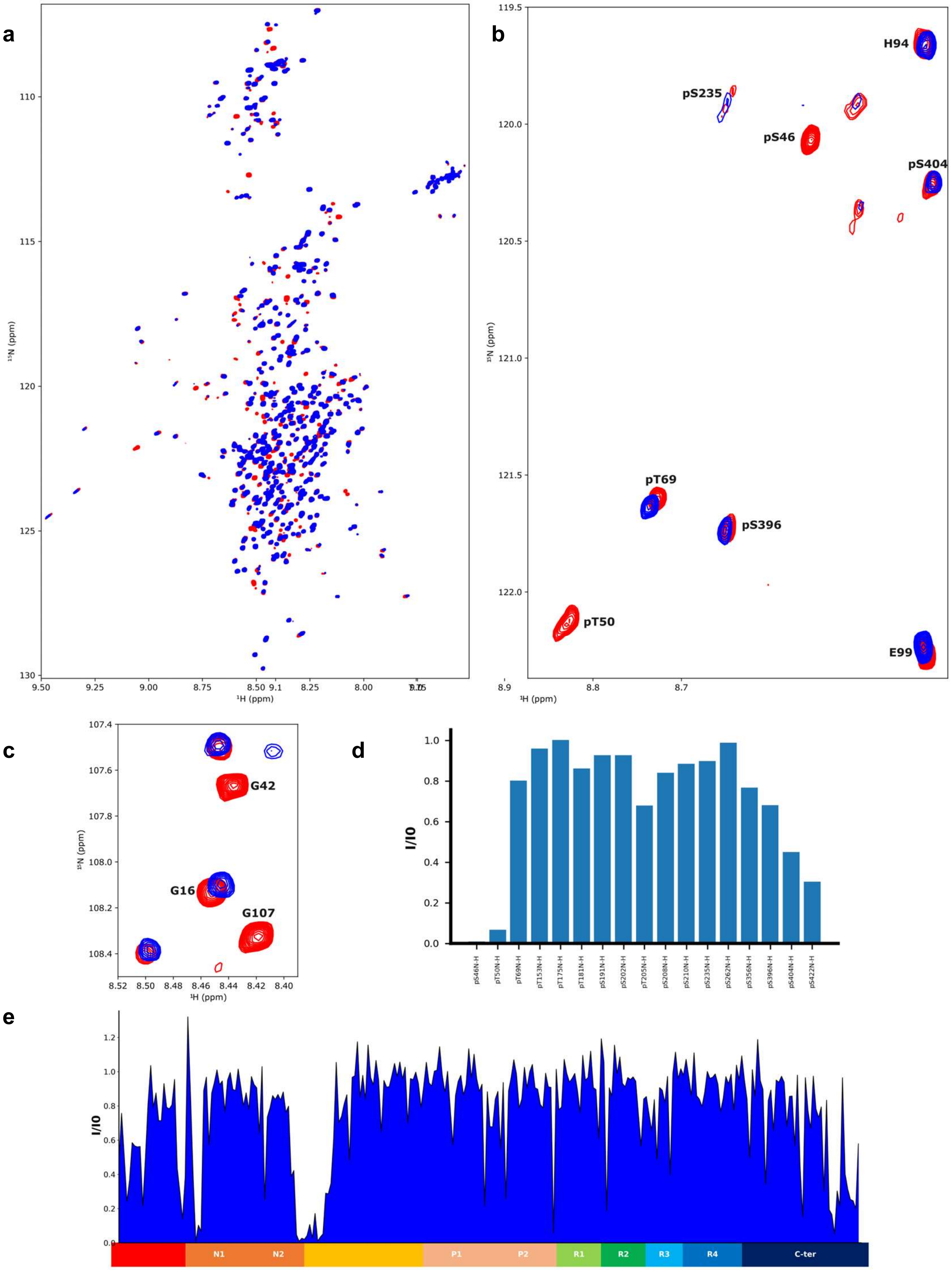


**Figure S4: 2D HSQC NMR experiments of MBE-phosphorylated tau in the presence of VHH F9-1**

**a.** Overlay of two-dimensional $^{1}H$, $^{15}N$ HSQC full spectra and (**b-c**) details of $^{15}N$-MBE-phosphorylated tau (in red) and $^{15}N$-MBE-phosphorylated tau mixed with unlabeled VHH F9-1 (in blue). The spectrum of $^{15}N$-MBE-phosphorylated tau in the presence of VHH F9-1 showed that resonances corresponding to residues in the N-terminal region were broadened beyond detection compared to the control spectrum. **d**. Normalized NMR intensities (I/I0) for phosphorylated tau residues **e**. Normalized NMR intensities (I/I0) along the tau sequence. I0 and I correspond to the resonance intensity when tau is free in solution or mixed with an equimolar amount of VHH F9-1 (I), respectively.

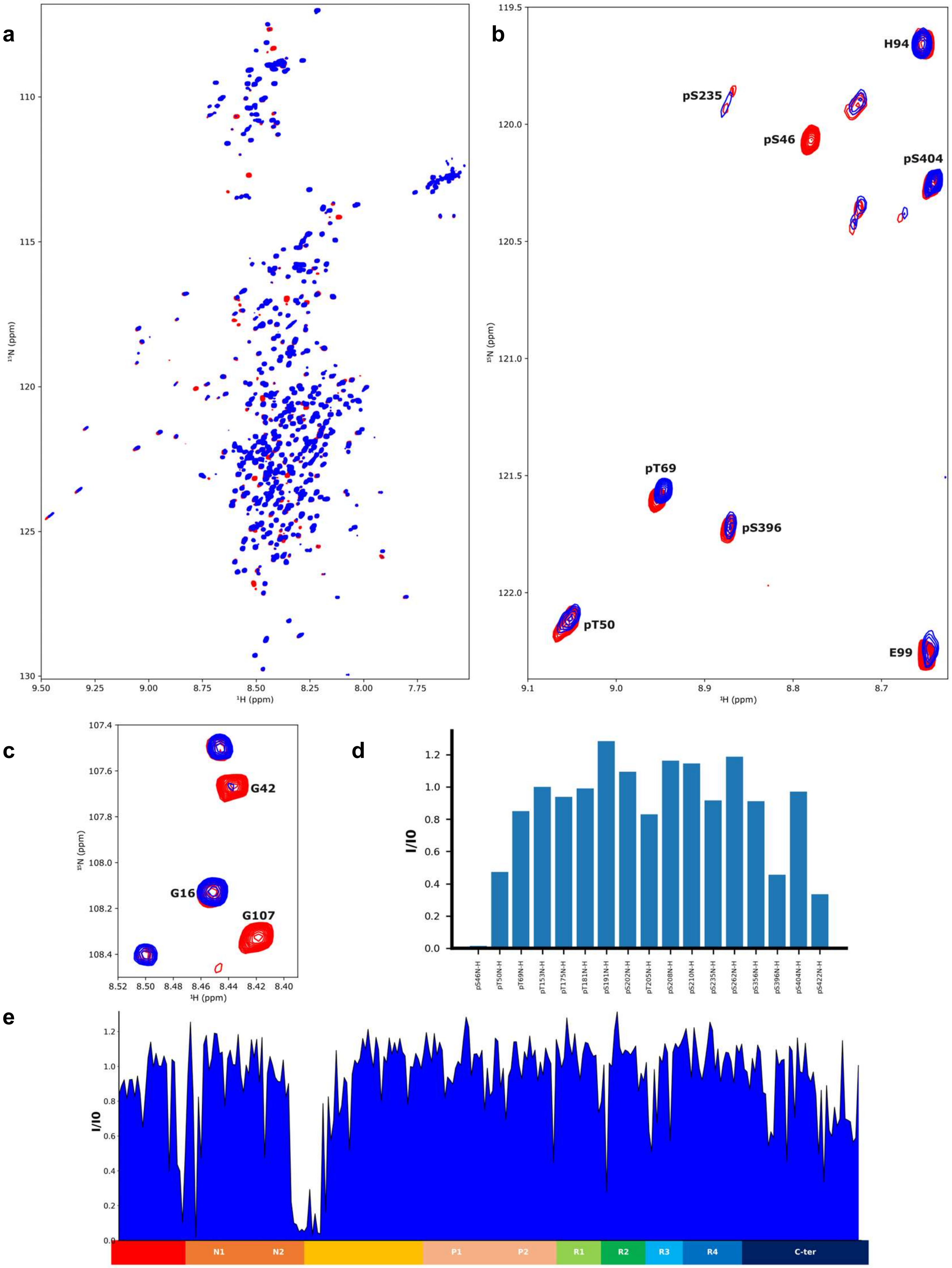


**Figure S5: 2D HSQC NMR experiments of MBE-phosphorylated tau in the presence of VHH C3-1**

**a.** Overlay of two-dimensional $^{1}H$, $^{15}N$ HSQC full spectra and (**b-c**) details of $^{15}N$-MBE-phosphorylated tau (in red) and $^{15}N$-MBE-phosphorylated tau mixed with unlabeled VHH C3-1 (in blue). **d**. Normalized NMR intensities (I/I0) for phosphorylated tau residues **e**. Normalized NMR intensities (I/I0) along the tau sequence. I0 and I correspond to the resonance intensity when tau is free in solution or mixed with an equimolar amount of VHH C3-1 (I), respectively.

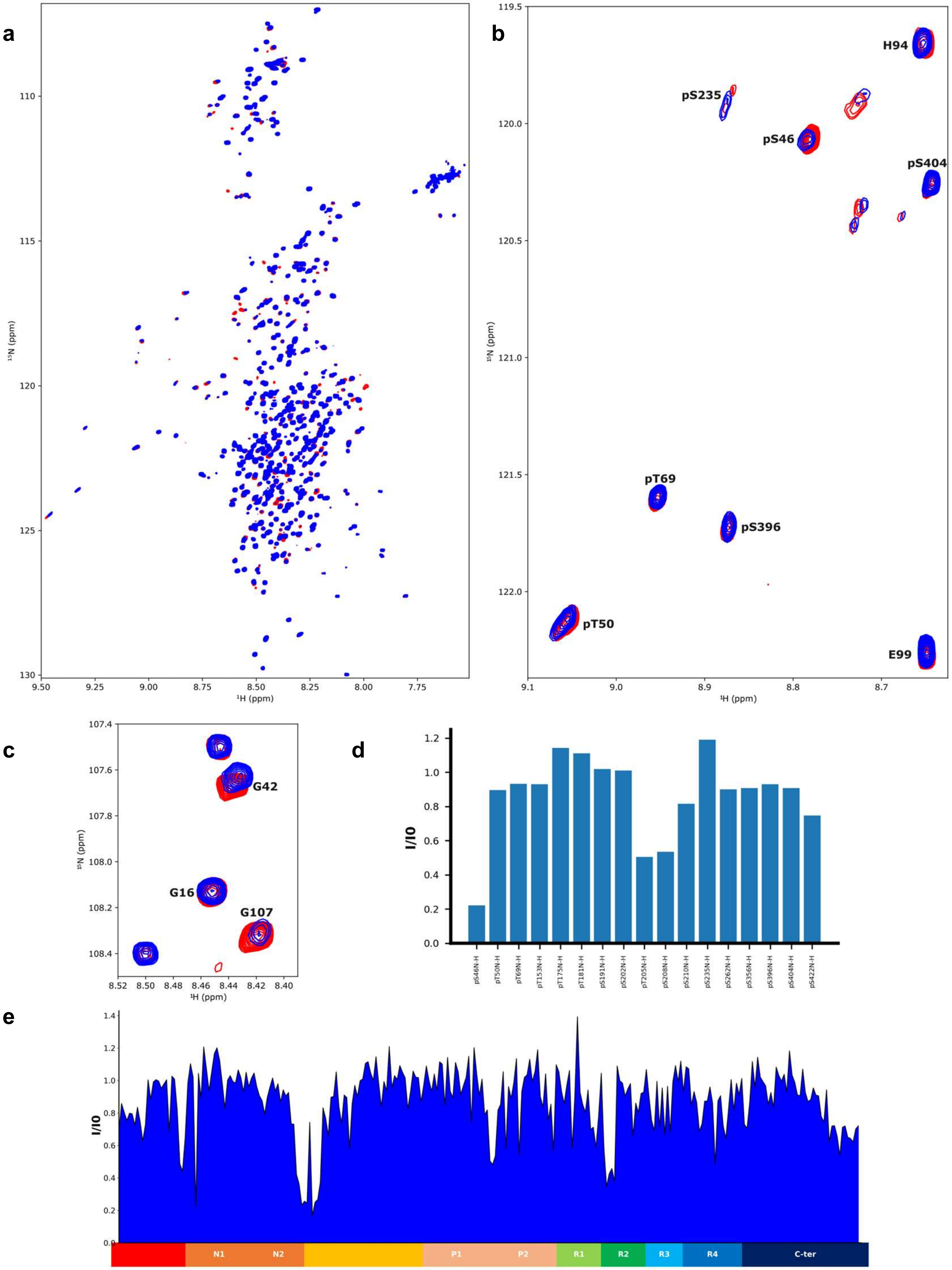



**Figure S6: 2D HSQC NMR experiments of MBE-phosphorylated tau in the presence of VHH F10-1**

**a.** Overlay of two-dimensional $^{1}H$, $^{15}N$ HSQC full spectra and (**b-c**) details of $^{15}N$-MBE-phosphorylated tau (in red) and $^{15}N$-MBE phosphorylated tau mixed with unlabeled VHH F10-1 (in blue). **d**. Normalized NMR intensities (I/I0) for phosphorylated tau residues **e**. Normalized NMR intensities (I/I0) along the tau sequence. I0 and I correspond to the resonance intensity when tau is free in solution or mixed with an equimolar amount of VHH F10-1 (I), respectively.

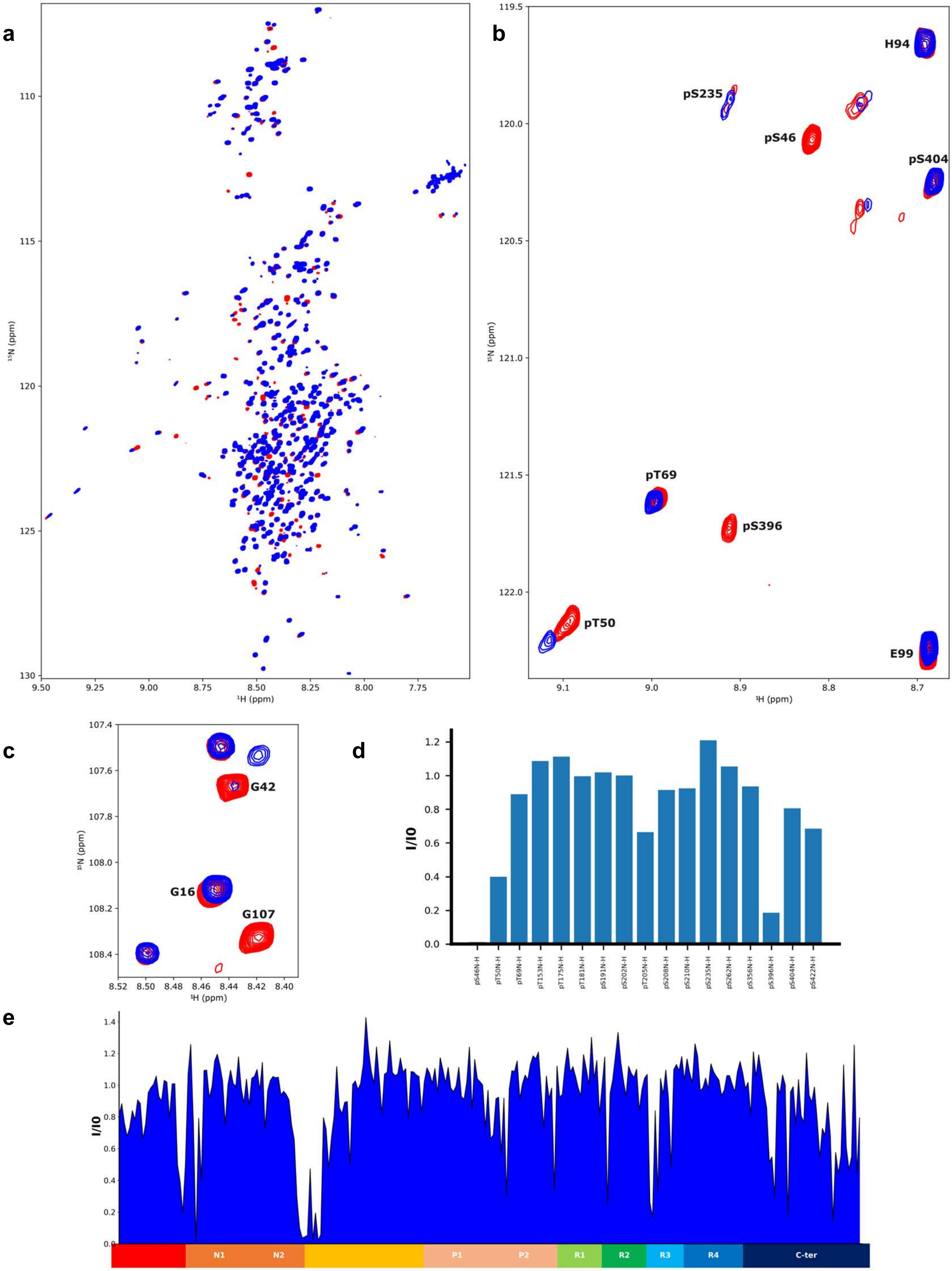


**Figure S7: 2D HSQC NMR experiments of MBE-phosphorylated tau in the presence of VHH D10-1**

**a.** Overlay of two-dimensional $^1H$, $^{15}N$ HSQC full spectra and (**b-c**) details of $^{15}N$-MBE-phosphorylated tau (in red) and $^{15}N$-MBE phosphorylated tau mixed with unlabeled VHH D10-1 (in blue). **d**. Normalized NMR intensities (I/I0) for phosphorylated tau residues **e**. Normalized NMR intensities (I/I0) along the tau sequence. I0 and I correspond to the resonance intensity when tau is free in solution or mixed with an equimolar amount of VHH D10-1 (I), respectively.

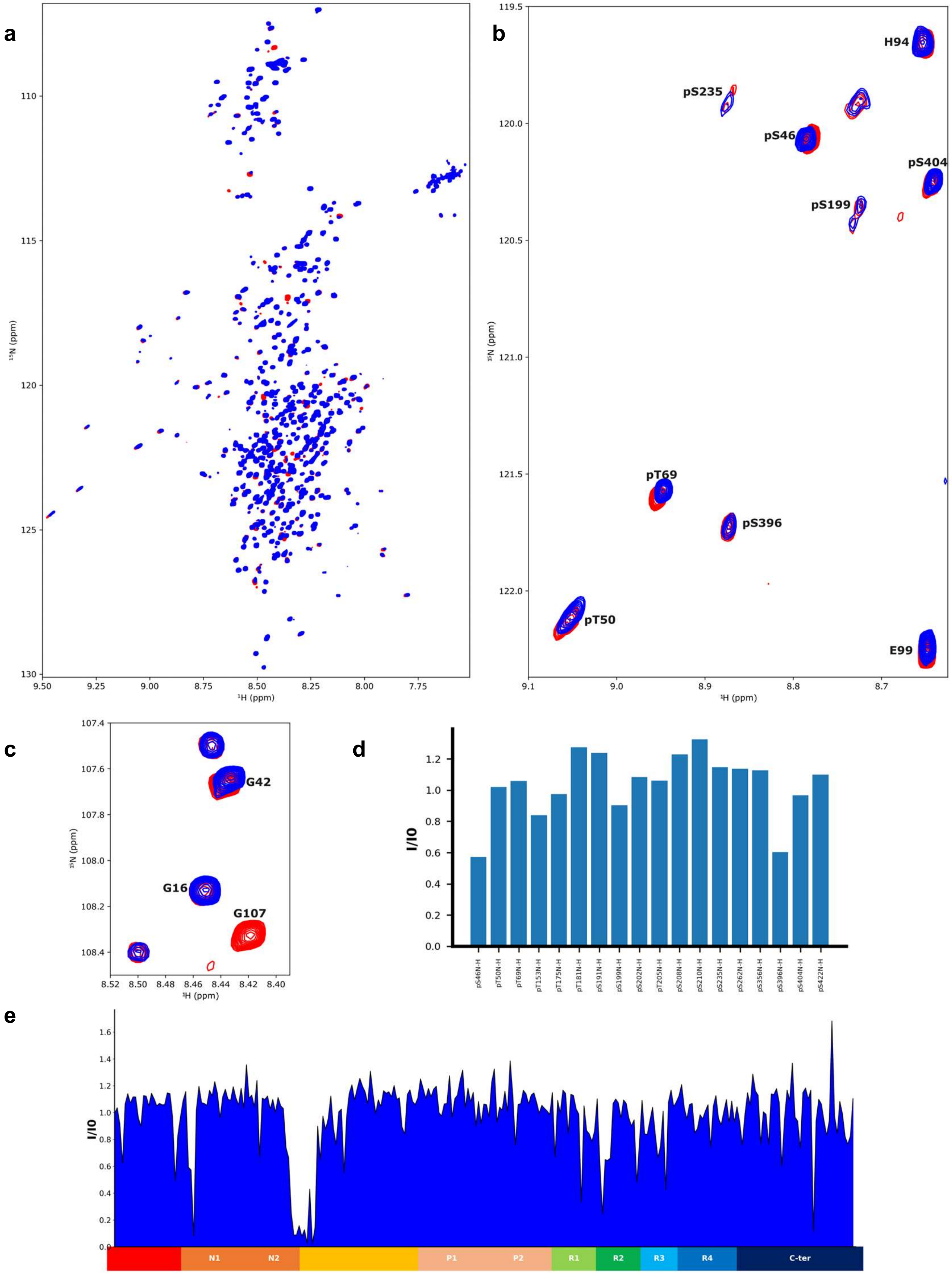


**Figure S8: 2D HSQC NMR experiments of MBE-phosphorylated tau in the presence of VHH F11-2**

**a.** Overlay of two-dimensional $^{1}H$, $^{15}N$ HSQC full spectra and (**b-c**) details of $^{15}N$-MBE-phosphorylated tau (in red) and $^{15}N$-MBE phosphorylated-tau mixed with unlabeled VHH F11-2 (in blue). **d**. Normalized NMR intensities (I/I0) for phosphorylated tau residues **e**. Normalized NMR intensities (I/I0) along the tau sequence. I0 and I correspond to the resonance intensity when tau is free in solution or mixed with an equimolar amount of VHH F11-2 (I), respectively.

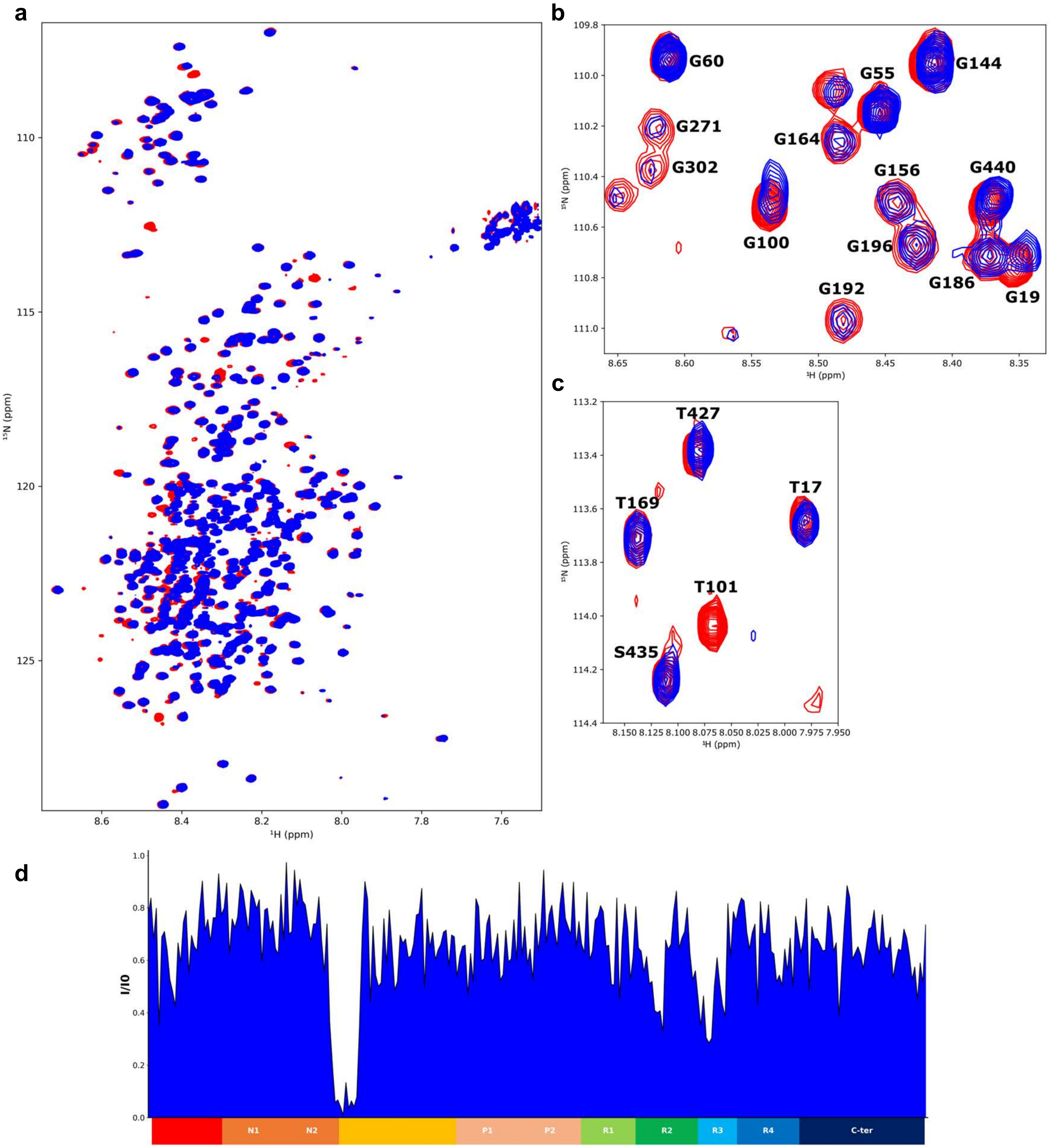


**Figure S9: 2D HSQC NMR experiments of non-phosphorylated tau in the presence of VHH E5-1**
**a**. Overlay of two-dimensional $^{1}H$, $^{15}N$ HSQC full spectra and (**b-c**) details of $^{15}N$ tau (in red) and $^{15}N$ tau mixed with unlabeled VHH E5-1 (in blue). The spectrum of tau in the presence of VHH E5-1 showed that resonances corresponding to residues in the N-terminal region were broadened beyond detection compared to the control spectrum. **d**. Normalized NMR intensities (I/I0) along the tau sequence. I0 and I correspond to the resonance intensity when tau is free in solution or mixed with an equimolar amount of VHH E5-1 (I), respectively.

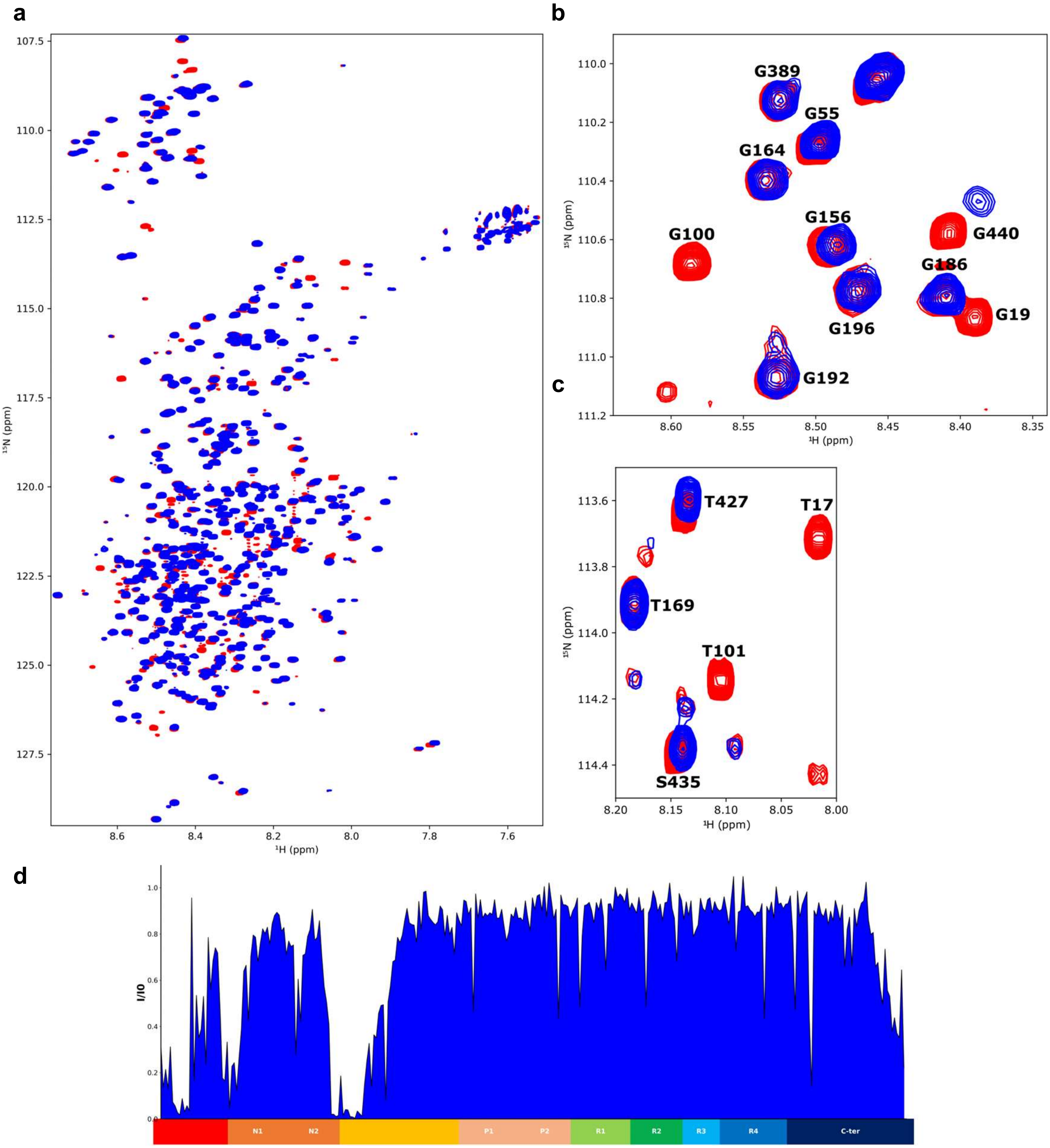



**Figure S10: 2D HSQC NMR experiments of non-phosphorylated tau in the presence of VHH G10-1**

**a**. Overlay of two-dimensional $^{1}H$, $^{15}N$ HSQC full spectra and (**b-c**) details of $^{15}N$ tau (in red) and $^{15}N$ tau mixed with unlabeled VHH G10-1 (in blue). The spectrum of tau in the presence of VHH G10-1 showed that resonances corresponding to N-terminal region were broadened beyond detection compared to the control spectrum. **d**. Normalized NMR intensities (I/I0) along the tau sequence. I0 and I correspond to the resonance intensity when tau is free in solution or mixed with an equimolar amount of VHH G10-1 (I), respectively.

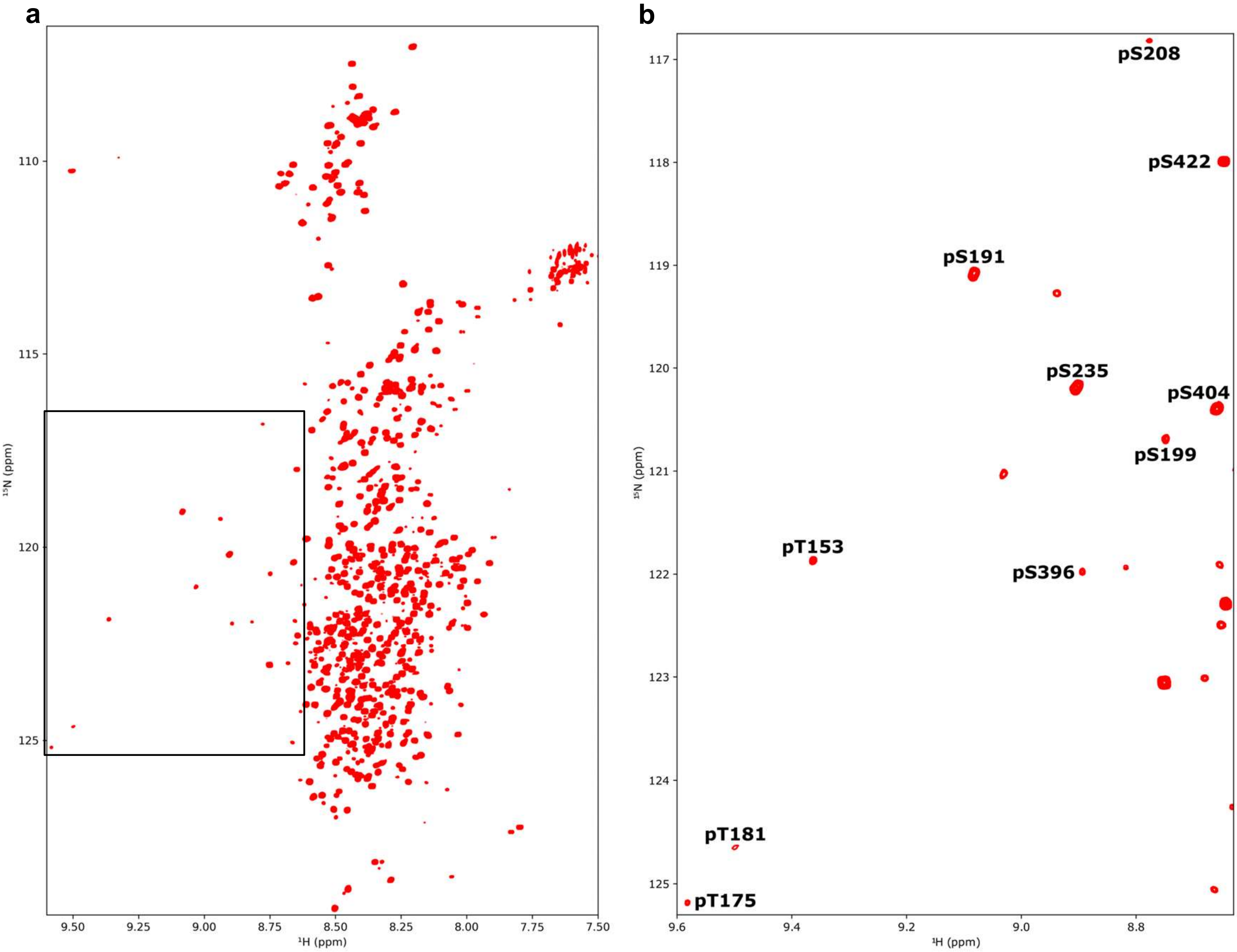



**Figure S11: tau2N4R phosphorylated *in vitro* by ERK2 kinase as seen by NMR 2D HSQC spectra.**
Two-dimensional $^{1}H$, $^{15}N$ HSQC full spectra (**a**) and details (**b**) of free full-length tau2N4R phosphorylated *in vitro* by ERK2 kinase. The enlarged region contains the resonances corresponding to the different phosphorylated tau residues.

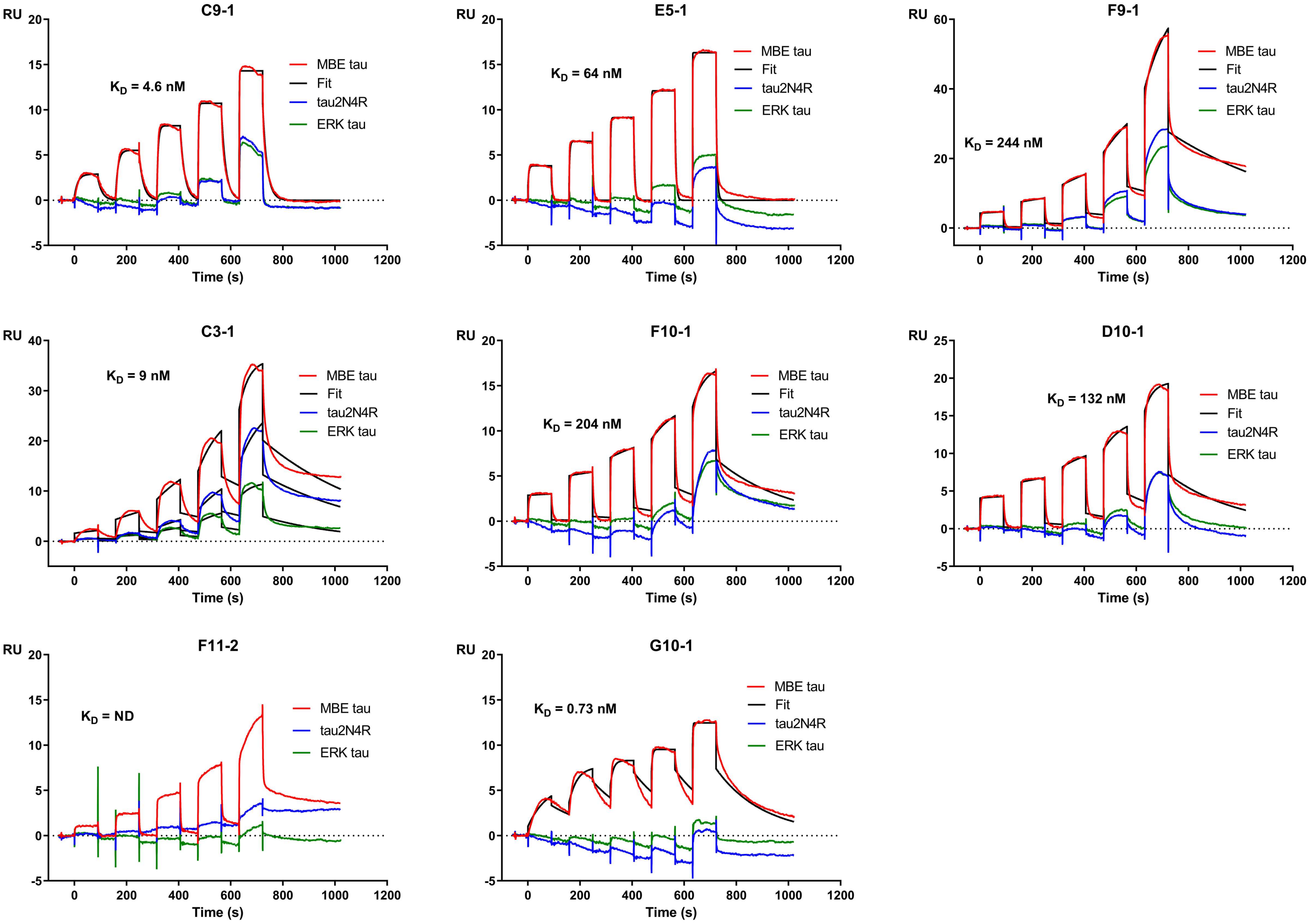


**Figure S12: Affinity parameters measured in single-cycle kinetics (SCK) for each VHH** Sensorgrams (reference-subtracted data) of SCK analysis performed on immobilized biotinylated MBE-phosphorylated tau (red curve), unphosphorylated tau (blue curve) or ERK-phosphorylated tau (green curve), with five injections of increasing concentrations of VHH. The sensorgrams are representative of two independent experiments. The $K_D$ values against MBE-phosphorylated tau are included in the sensorgram. Black lines correspond to the fitted curves, when applicable. The red, blue, and green lines correspond to the measurements.

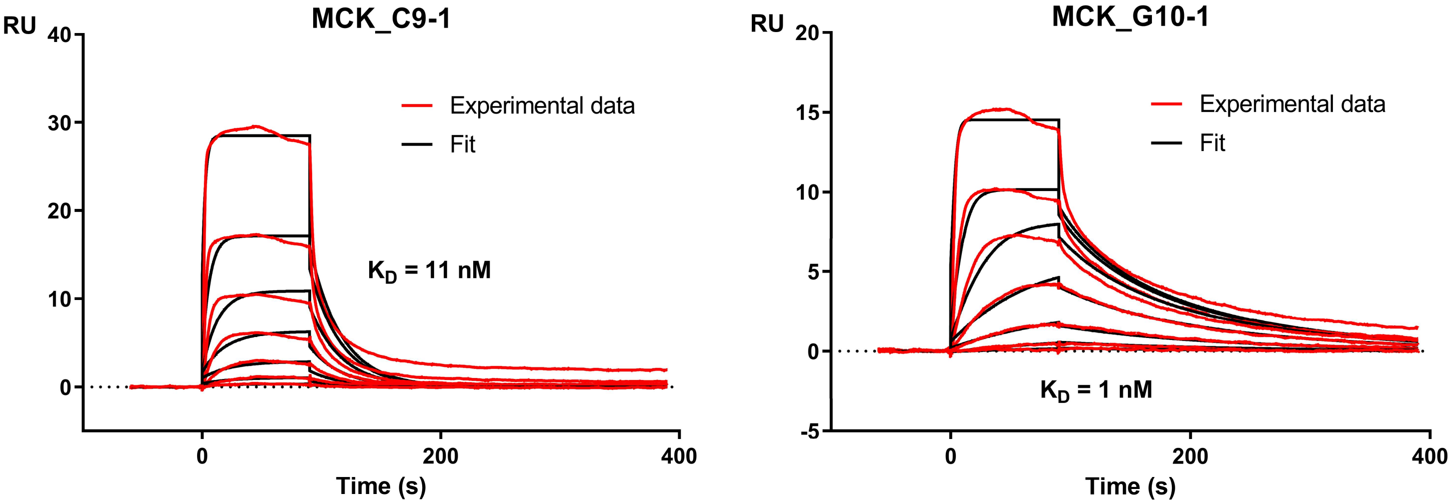


**Figure S13: Anti-phosphorylated tau VHHs C9-1 and G10-1 bind with a strong affinity to tau phosphorylated by mouse brain extract.**
Sensorgrams (reference subtracted data) of multi-cycle kinetics (MCK) analysis performed on immobilized biotinylated MBE-phosphorylated tau, with injections of increasing concentrations of VHH C9-1 or VHH G10-1 (from 0.15 nM to 111 nM and from 35 pM to 33 nM, respectively; n = 2 independent experiments). Black lines correspond to the fitted curves, red lines correspond to the measurements. $K_D$s were obtained using the kinetic model.

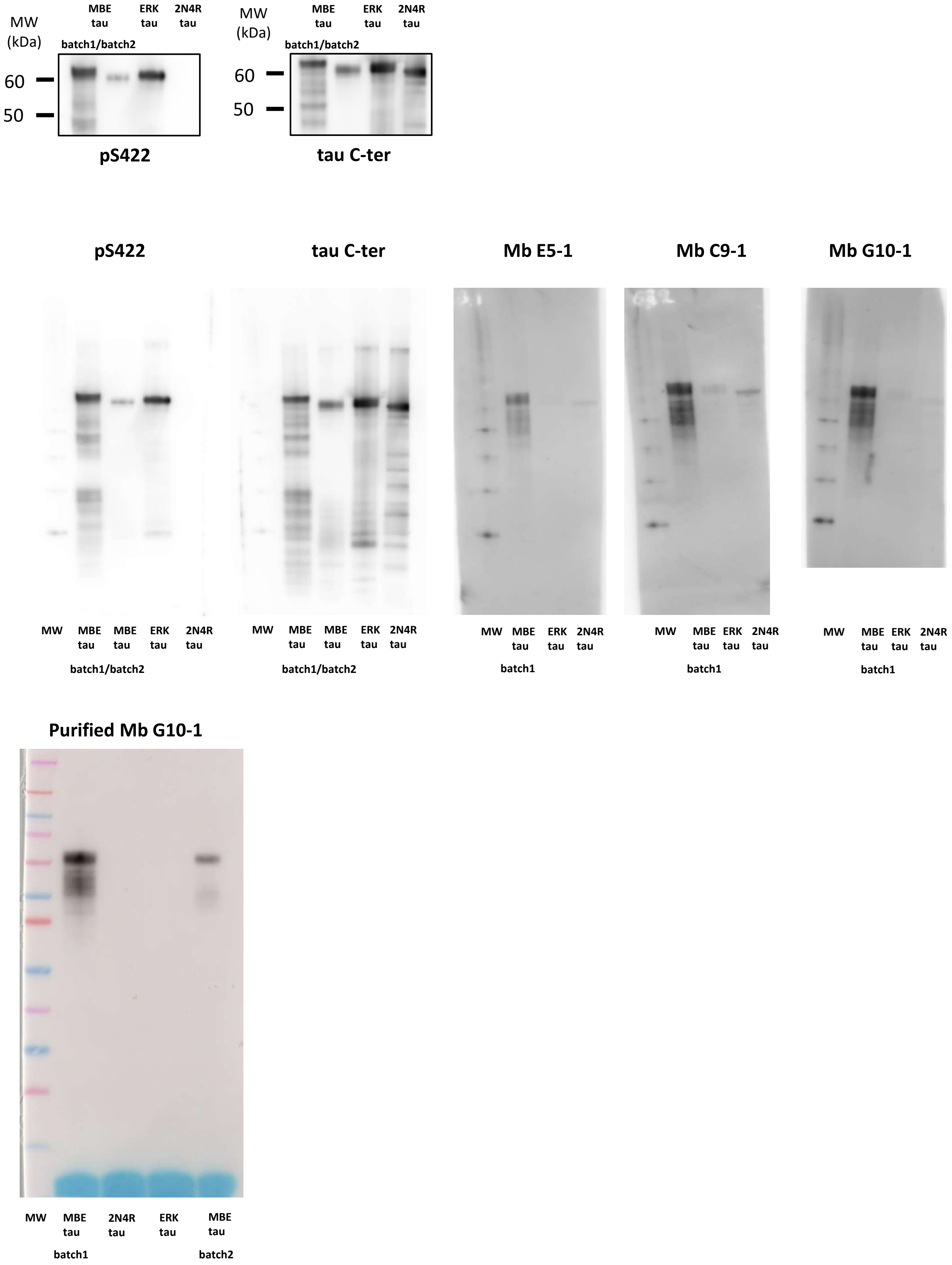


**Figure S14: Recombinant tau detection by anti-tau antibodies.**
Western blot analysis was used to detect the following: recombinant tau phosphorylated by mouse brain extract (MBE tau; two independent batches), tau phosphorylated by ERK2 kinase (ERK tau), and the non-phosphorylated tau2N4R isoform (tau2N4R). Anti-tau pS422 and C-terminal antibodies were used as controls (see details and complete blots). TauN-P Mbs were assayed with the same loaded tau samples. The complete blots assayed with the TauN-P Mbs correspond to the blot details shown in **Figure 4b**.

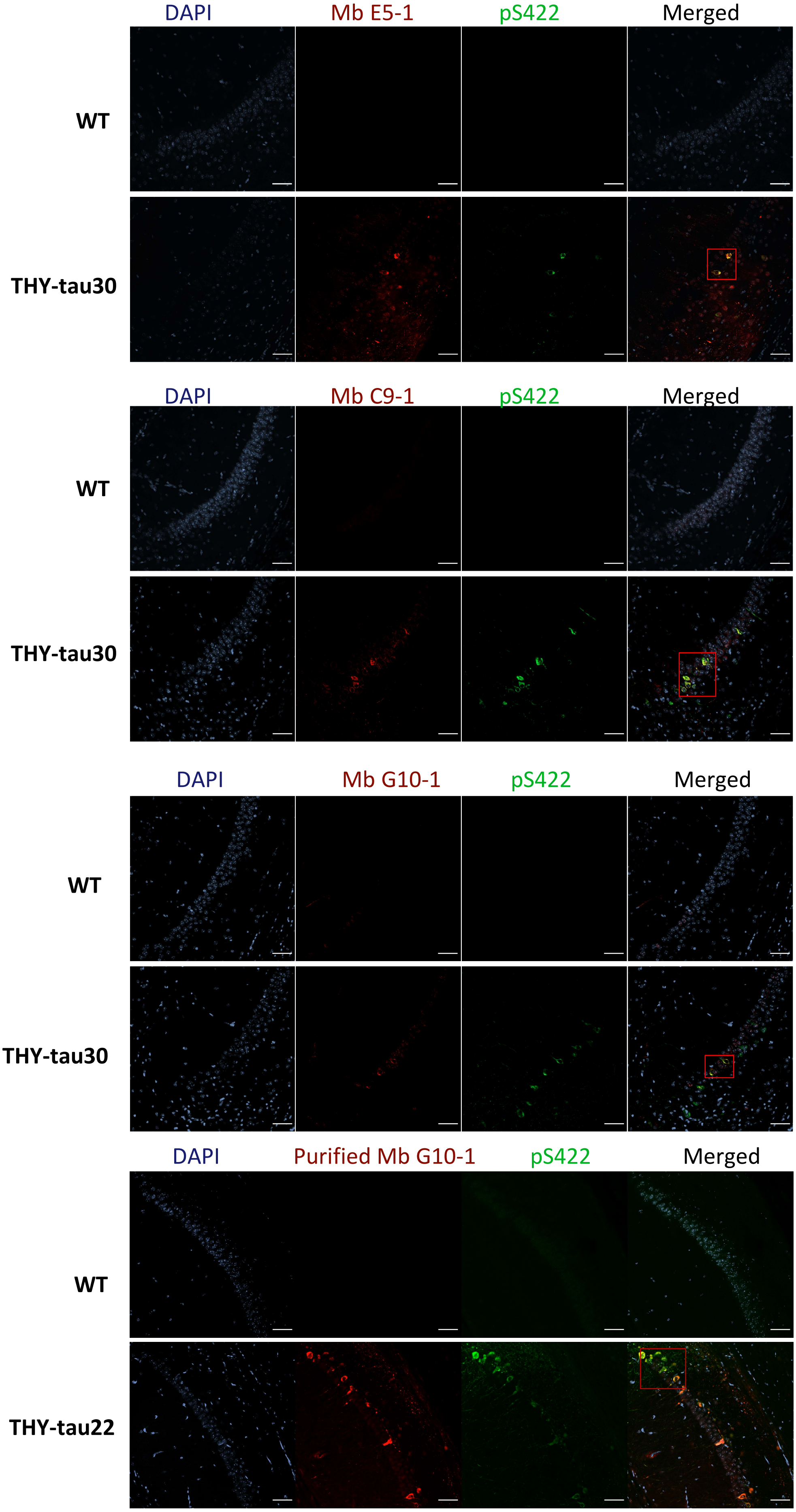


**Figure S15. Colocalization of TauN-P minibodies and pS422 fluorescence in hippocampal CA1.**
Representative immunofluorescence images showing minibody signal (red), pS422 signal (green), and the corresponding merged images in WT, THY-tau30 and THY-tau22 (for experiment with purified Mb G10-1) mouse hippocampi. Enlarged images of the boxed regions are shown in Figure 5. Scale bars: 50 μm. Objective 20X.

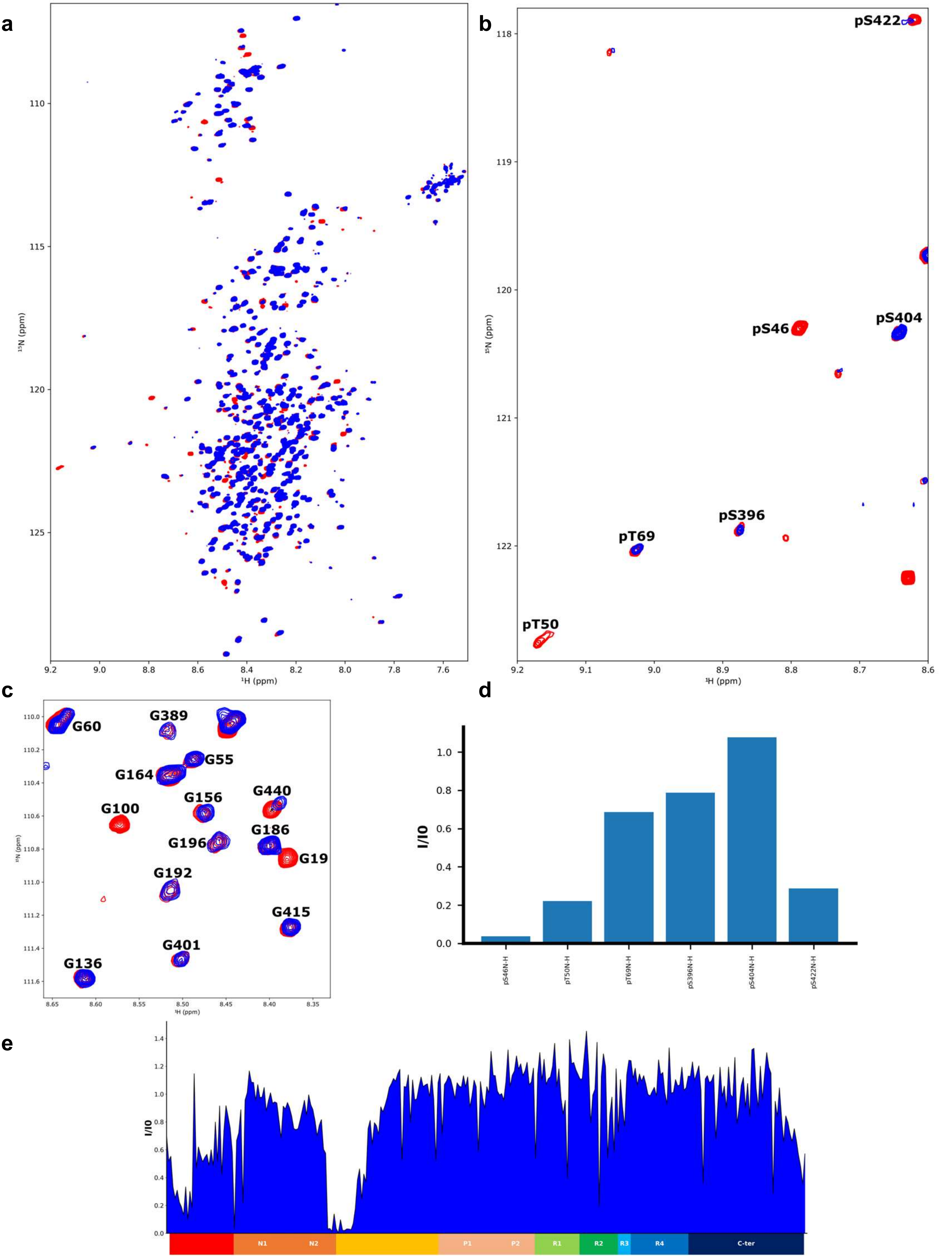


**Figure S16: 2D HSQC NMR experiments of MBE-phosphorylated tau (batch2), in the presence of VHH G10-1**

**a**. Overlay of two-dimensional $^{1}H$, $^{15}N$ HSQC full spectra and (**b-c**) details of $^{15}N$-MBE-phosphorylated tau, in red and the $^{15}N$-MBE-phosphorylated tau mixed with unlabeled VHH G10-1, in blue. The spectrum of $^{15}N$-MBE-phosphorylated tau in the presence of VHH G10-1 showed that resonances corresponding to N-terminal region were broadened beyond detection compared to the control spectrum. **d**. Normalized NMR intensities (I/I0) along the phosphorylated tau residues. **e**. Normalized NMR intensities (I/I0) along the tau residues. I0 and I correspond to the resonance intensity when tau is free in solution or mixed with an equimolar amount of VHH G10-1 (I), respectively.
